# Combinatorial control of membrane architecture by a bacterial ferrosome protein

**DOI:** 10.64898/2026.12.03.771064

**Authors:** Rong Sun, Zhuqing Mao, Siqi Li, Liang Chen, Zihui Jia, Yifan Wang, Benjamin P. Bratton, Hualiang Pi, Eric P. Skaar, Qiangjun Zhou

**Affiliations:** Department of Cell and Developmental Biology, Vanderbilt University, Nashville, TN, USA; Guangdong Provincial Key Laboratory of Biocomputing, Key Laboratory of Digital Life and Medicine, Guangzhou Institutes of Biomedicine and Health, Chinese Academy of Sciences, Guangzhou 510530, China; College of Resources and Environment, Huazhong Agricultural University, Wuhan 430070, China; State Key Laboratory of Agricultural Microbiology, Huazhong Agricultural University, Wuhan 430070, China; Vanderbilt Brain Institute, Vanderbilt University School of Medicine, Nashville, TN, USA; Center for Structural Biology, Vanderbilt University School of Medicine, Nashville, TN, USA; Vanderbilt Kennedy Center, Vanderbilt University Medical Center, Nashville, TN, USA; Vanderbilt Institute for Infection, Immunology, and Inflammation, Vanderbilt University, Nashville, TN, USA; Department of Pathology, Microbiology, & Immunology, Vanderbilt University Medical Center, Nashville, TN, USA; Department of Microbial Pathogenesis and Microbial Sciences Institute, Yale University School of Medicine, New Haven, CT, USA

**Keywords:** ferrosome, bacterial organelle, membrane remodeling, amphipathic helix, membrane topology, cryo-electron tomography, principal curvature, shape index, *Clostridioides difficile*

## Abstract

Biological membranes adopt diverse three-dimensional architectures, yet how a limited set of molecular elements collectively specifies these architectures beyond generating curvature is poorly understood. Here, we investigate the evolutionarily conserved ferrosome machinery using the 131-residue FezA protein from *Clostridioides difficile* expressed in *Escherichia coli*. Combining systematic molecular dissection, cryo-electron tomography, and quantitative three-dimensional morphometry, we reveal how simple molecular combinations generate an architectural spectrum spanning from quasi-planar membranes to enclosed three-dimensional compartments. We distinguish membrane bending from geometric specification and show how context-dependent, potentially opposing molecular activities shape membrane architecture, while protein cooperation promotes uniformity in compartment size and shape. Our findings reveal a combinatorial principle of membrane morphogenesis, linking molecular simplicity to architectural complexity and precision. This work offers insights into the emergence of intracellular compartmentalization from simple molecular machinery and provides a framework for uncovering previously unrecognized functions of membrane-remodeling proteins across biological systems, and engineering membrane-bound organelles.

## INTRODUCTION

Membrane-bound organelles organize cellular processes within spatially and biochemically distinct environments. Their membranes adopt diverse architectures, from spherical transport vesicles and elongated endoplasmic reticulum (ER) tubules to stacked Golgi cisternae and tightly spaced mitochondrial cristae. Studies of eukaryotic cells have revealed diverse molecular strategies for shaping membranes,^1–3^ including BAR and I-BAR domain proteins that bend membranes in opposite directions,^4^ ESCRT complexes that mediate reverse-topology membrane remodeling,^5^ COPI and COPII coats that shape transport vesicles, and reticulons that generate and stabilize ER tubules.^6^ These studies have established how curvature generation and protein organization contribute to specific membrane architectures. Much less is understood about how architectural diversity and precision can emerge from relatively simple molecular machinery. Bacterial organelles offer tractable systems for addressing this question. Genetic dissection of magnetosomes, which allow bacteria to orient in magnetic fields, has separated membrane biogenesis, protein targeting, and mineralization.^7^ Transfer of magnetosome *mam* gene clusters, which encode the molecular machinery for magnetosome biogenesis, can reconstitute organelle formation in a heterologous host.^8^ Simpler organelle systems thus offer an opportunity to examine how individual proteins and their constituent regions specify membrane architecture and to explore the molecular basis of intracellular compartmentalization.

Ferrosomes are iron-storage organelles recently discovered in phylogenetically diverse bacteria and archaea. Grant *et al.* identified distinct *fez* gene clusters that govern ferrosome biogenesis and can confer organelle formation in heterologous hosts.^9^ In the bacterial pathogen *Clostridioides difficile*, ferrosomes contain iron-phosphate biominerals and contribute to iron homeostasis and resistance to host nutritional immunity during infection.^10^ FezA, a small, predicted membrane protein, and FezB, a P_1B6_-type ATPase implicated in iron transport, associate with native ferrosomes and are required for formation of iron-containing ferrosomes.^10^ Expression of the complete *C. difficile fezXAB* locus, but not FezA and FezB alone, in *Bacillus subtilis* supported the formation of iron-enriched granules under the conditions tested.^10^ The distribution of ferrosome-associated machinery across phylogenetically diverse bacteria suggests that ferrosome biogenesis represents a widely distributed strategy for intracellular compartmentalization.^9,10^ Despite these advances, the molecular mechanisms underlying ferrosome membrane morphogenesis are poorly understood. Although membrane transport proteins are primarily characterized by their transport activities, eukaryotic P4-ATPases and mitochondrial F_1_F_o_-ATP synthase, and the magnetosome transporter MamB also contribute to membrane architecture.^11–15^ These examples raise the possibility that FezB contributes to ferrosome morphogenesis beyond its proposed role in iron transport. Dissecting the membrane-remodeling activities of FezA and FezB separately from iron biomineralization may reveal fundamental principles of organelle morphogenesis and provide insights into how organelle architecture and biochemical function are coordinated within a compact molecular system.

Membrane curvature can arise through asymmetric insertion of amphipathic helices, protein scaffolding, lipid redistribution, or protein crowding.^2,3,16^ Membrane geometry also depends on the directional distribution of bending and the organization of neighboring surfaces.^17–23^ Bacterial PspA and Vipp1 illustrate how protein assemblies shape membranes.^24–26^ In eukaryotic systems, reticulons and REEPs combine membrane-embedded and amphipathic elements to generate curvature.^6,18^ Heterologous expression of eukaryotic caveolin generates caveola-like vesicles in *E. coli*,^27^ and domain dissection shows that related constructs can instead generate tubules.^28^ Because expression of unrelated membrane proteins can also induce internal membrane growth and expansion, or formation of tubules or stacks in *E. coli*,^29,30^ the presence of additional membrane alone is not evidence of a specific remodeling mechanism. We therefore examine how controlled changes in molecular composition influence membrane geometry and organization.

Here, we have used heterologous expression of the 131-residue FezA protein in *E. coli* to examine how a simple molecular system specifies membrane architecture. By varying its constituent regions, membrane attachment, and coexpression with FezB, we generate a spectrum of membrane forms spanning a wide variety of morphologies, including quasi-planar multilamellar layers, cylindrical tubules, irregular and connected membranes, and nanoscale vesicles. Combining fluorescence microscopy, cryogenic correlative light and electron microscopy (cryo-CLEM), cryo-electron tomography (cryo-ET), topology reporters, and quantitative three-dimensional morphometry, we distinguish local bending magnitude, directional geometry, intermembrane organization, and compartment uniformity. Together, our findings reveal how cooperative and potentially opposing molecular activities can generate architectural diversity and precision, linking molecular simplicity to the complexity of intracellular membrane organization.

## RESULTS

### FezA and FezB coexpression generates ferrosome-like vesicles in *E. coli*

To investigate whether bacterial ferrosome proteins can specify membrane architecture in a bacterium lacking native ferrosome machinery, we coexpressed the *C. difficile* ferrosome proteins FezA (131 residues) and FezB (699 residues) in *E. coli* from a pETDuet-1-based vector (hereafter referred to as the FezAB condition; Figure 1A). This heterologous system allows us to examine the architectural effects of FezA and FezB outside the native iron-storage context.

**Figure 1.**
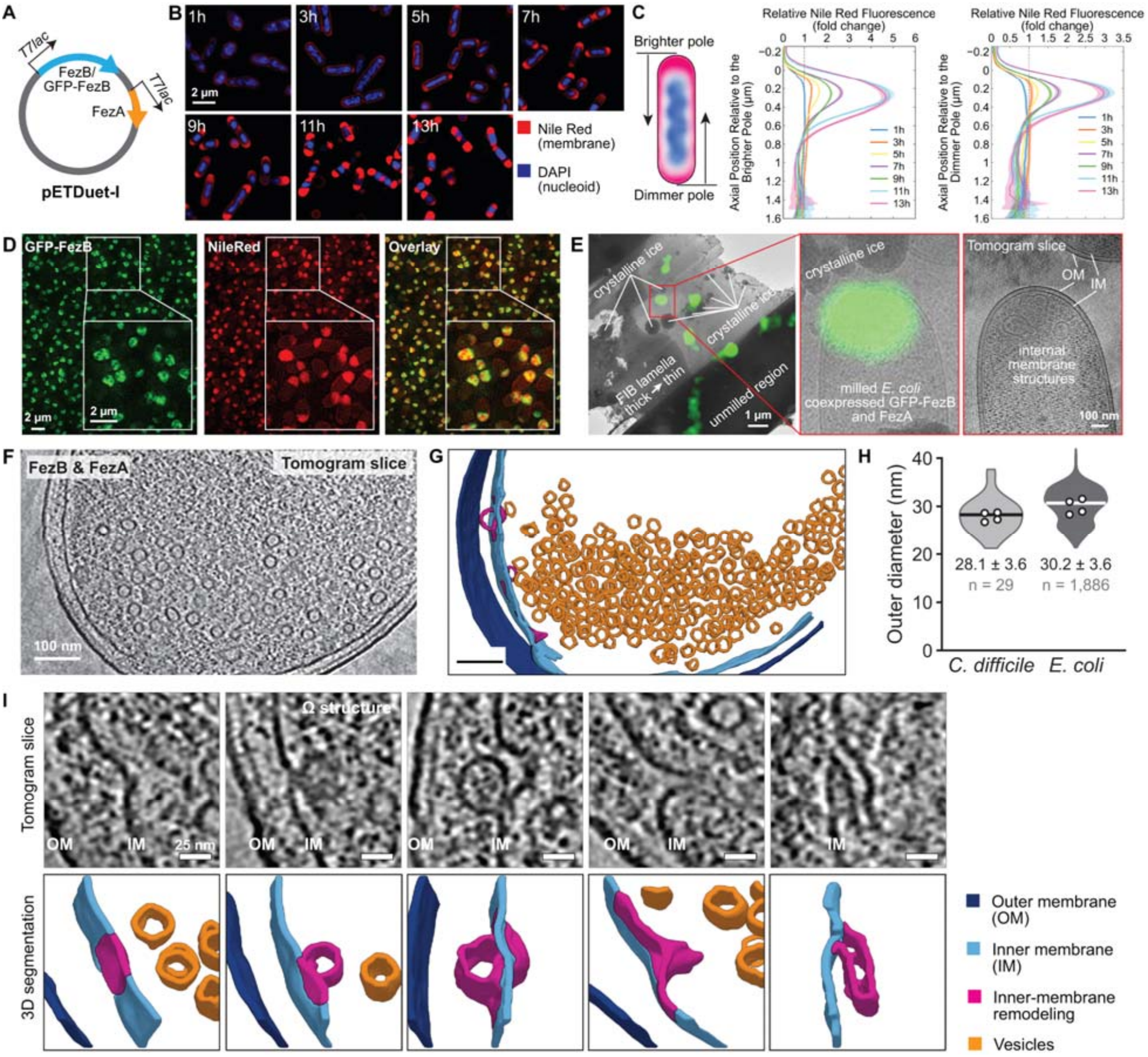
FezA and FezB coexpression generates ferrosome-like vesicles in *E. coli*. (A) pETDuet-1-based coexpression design. (B) Nile Red (red) and DAPI (blue) fluorescence images from 1 to 13 h. (C) Axial alignment schematic and mean Nile Red profiles relative to the membrane edge of the brighter and dimmer poles. (D) GFP–FezB (green), Nile Red (red) and merged fluorescence fields with magnified regions. (E) Cryo-CLEM montage, GFP-positive region and correlated tomographic slice. (F and G) Representative tomographic slice and 3D segmentation of *E. coli* coexpressing FezA and FezB. (H) Vesicle outer diameter in native *C. difficile* and heterologous *E. coli* (28.1 ± 3.6 and 30.2 ± 3.6 nm; mean ± SD; n = 29 and 1,886 vesicles, respectively). (I) Representative inner-membrane remodeling profiles and corresponding segmentations. OM, outer membrane (dark blue); IM, inner membrane (light blue); remodeling, magenta; vesicles, orange. In C, shading denotes pointwise 95% cell-level bootstrap intervals; intensities are normalized to the group-specific mid-cell reference. Scale bars: 2 μm (B and D); 1 μm (E, montage); 100 nm (E, tomographic slice, F and G); and 25 nm (I).

To monitor changes in membrane-associated fluorescence over time, cells were stained with Nile Red, a lipid-sensitive fluorescent probe,^31^ and DAPI, a nucleoid marker. During the 13-h time course, Nile Red fluorescence shifted from a predominantly peripheral distribution to pronounced polar enrichment (Figure 1B; Figure S1). Fluorescence was quantified along the cell axis, aligning profiles to each pole and distinguishing the brighter from the dimmer pole. Both poles showed progressive enrichment relative to the mid-cell signal, with a greater increase at the brighter pole (Figure 1C). This redistribution identifies sites of FezAB-associated membrane remodeling for subsequent structural analysis, although Nile Red fluorescence is sensitive to its local environment and does not directly measure membrane mass.

To determine whether FezB localizes to these regions, we coexpressed GFP–FezB with FezA. GFP fluorescence overlapped with enriched Nile Red signals (Figure 1D). Cryo-CLEM identified internal membrane structures in GFP-positive regions, whereas no conspicuous internal membrane structures were detected in an examined GFP-negative region (Figure 1E; Figure S2). These observations connect polar fluorescence enrichment to internal membrane formation and support regional association of FezB with the induced membranes.

Cryo-ET revealed numerous small membrane-bound structures near the cell envelope and poles (Figure 1F). Three-dimensional segmentation showed that these structures were predominantly near-spherical vesicles (Figure 1G; Video S1). Their outer diameters (30.2 ± 3.6 nm; n = 1,886 vesicles) closely resembled those of empty or partially iron-loaded native *C. difficile* ferrosomes^10^ (28.1 ± 3.6 nm; n = 29 vesicles; mean ± SD; Figure 1H). Thus, FezA and FezB coexpression recapitulates key morphological features of native ferrosomes in a heterologous host. We refer to these compartments as ferrosome-like vesicles, without implying demonstrated iron-storage activity.

To investigate the origin of these vesicles, we examined the inner membrane near vesicle accumulations. Tomographic slices and three-dimensional segmentations revealed local membrane deformations, inward invaginations, and Ω-shaped profiles (Figure 1I). These configurations support an inner-membrane origin for the ferrosome-like compartments, although static tomograms cannot establish the sequence of budding or scission events. We next asked whether the two proteins have distinct roles in membrane formation and vesicle geometry.

### FezA drives diverse membrane remodeling, whereas FezB coexpression favors uniform vesicles

To distinguish the contributions of FezA and FezB, we compared *E. coli* expressing GFP alone, FezA coexpressed with GFP (hereafter, the FezA condition), or FezB coexpressed with GFP (hereafter, the FezB condition). Unless otherwise indicated, all FezA variants examined by cryo-ET in subsequent experiments were coexpressed with GFP. Polar Nile Red enrichment was pronounced in the FezA condition but much weaker in the FezB condition (Figures 2A and 2B), suggesting that FezA is the principal contributor to the membrane-associated fluorescence phenotype. For most GFP-bearing constructs, GFP is expressed independently from the second cassette of the pETDuet-1 vector. The accompanying GFP channel provides indirect support for construct expression but does not establish the abundance, stability, or localization of the target protein (Figure S3).

**Figure 2.**
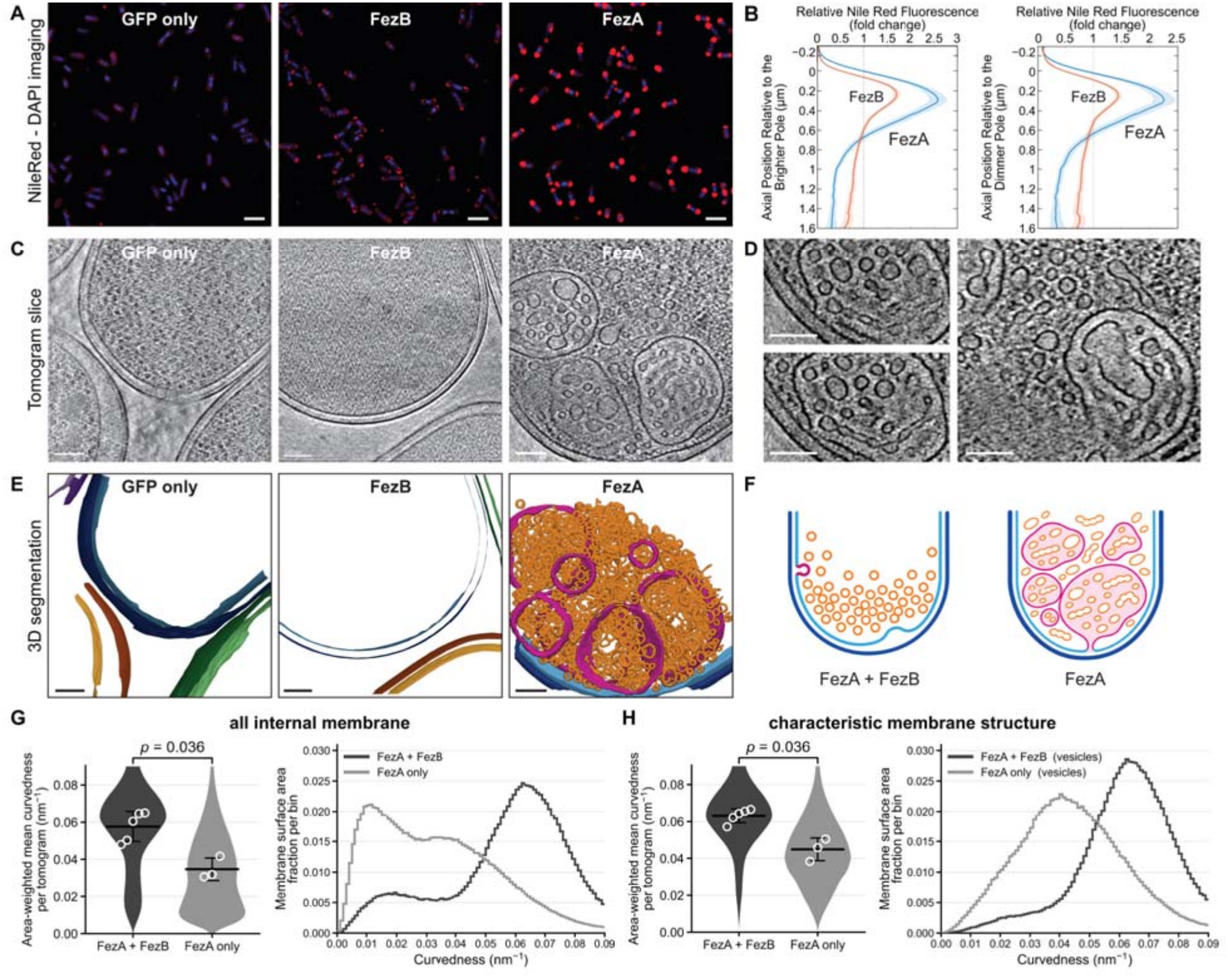
FezA alone induces heterogeneous membranes, whereas FezAB coexpression favors vesicular organization. (A) Representative Nile Red/DAPI fields for GFP alone, FezB and FezA. (B) Mean axial Nile Red profiles relative to the brighter and dimmer poles. (C) Representative tomographic slices for the three conditions. (D) Enlarged examples of nested compartments and beaded membranes in FezA-expressing cells. (E) Corresponding 3D segmentations. (F) Schematics of the predominant membrane architectures induced by FezAB coexpression or FezA. (G and H) Curvedness of all internal membranes (G) and characteristic vesicular structures (H). Left, violin plots of membrane surface-area distributions, with dots indicating tomogram-level area-weighted means and bars indicating group mean ± SD; right, surface-area fraction per curvedness bin. *p* = 0.036 in both comparisons (two-sided exact Mann–Whitney U test on tomogram-level area-weighted means, unadjusted; n = 5 and 3 tomograms for FezAB and FezA, respectively). See Figures S5 and S6 for morphology-resolved analysis. Schematics are not to scale. Scale bars: 3 μm (A); 100 nm (C and E); and 50 nm (D).

Cryo-ET and three-dimensional segmentation revealed no conspicuous internal membrane accumulations in the representative GFP-only or FezB volumes (Figures 2C and 2E; Videos S2 and S3), although occasional invaginations or vesicle-like profiles occurred in both conditions (Figure S4). In contrast, FezA alone induced extensive internal membrane formation (Figures 2C–2E; Video S4), demonstrating that FezB is not required for this phenotype in *E. coli*. Consistent with this finding, Ferrara *et al.* (accompanying manuscript) observe ferrosome-like vesicles in *C. difficile* lacking FezB under Fur-derepressed conditions. FezA alone generated small vesicles, interconnected or beaded membranes, and larger compartments enclosing smaller membrane structures (Figures 2C–2F). The coexistence of these distinct membrane architectures within individual cells raises the possibility that variations in local FezA density and/or higher-order assembly contribute to architectural diversity. The contrast with the relatively uniform FezAB-induced vesicles indicates that membrane formation and the specification of uniform vesicular architecture are distinguishable activities. The connected membranes also raise the possibility that FezB influences vesicle individualization, which we examine quantitatively below.

To quantify architectural differences, curvedness, which is a measure of the magnitude of local membrane bending derived from the two principal curvatures,^32^ was measured across all internal membranes (Figure 2G). FezAB coexpression shifted the membrane-area distribution toward higher curvedness and increased the area-weighted mean curvedness per tomogram (*p* = 0.036). Because FezA alone also generates large compartments, the analysis was repeated using the characteristic membrane structures (small vesicular structures in both conditions, excluding larger compartments and other membrane fragments; Figure 2H; Figures S5A–C and S6A–C). The higher curvedness upon FezAB coexpression persisted (*p* = 0.036), indicating that the difference is not explained solely by the large compartments in FezA-expressing cells.

Individual vesicles also had smaller mid-membrane xy diameters in the FezAB coexpression condition (26.6 versus 32.1 nm; Figure S5E). The mean-curvedness comparisons use the mesh-quality cutoff specified in STAR Methods; analyses of tomogram medians without that cutoff support the same group difference. Thus, FezAB coexpression is associated with stronger bending within the characteristic vesicular structures, as well as a shift in overall architecture.

These results identify FezA as a membrane-remodeling protein capable of generating multiple architectures and reveal that FezAB coexpression refines its output. We next investigated how the constituent regions of FezA contribute to these distinct membrane structures.

### Distinct FezA regions favor curved vesicles or multilamellar membranes

Sequence analysis and an AlphaFold model^33^ suggested that FezA is organized into three distinct regions: an N-terminal hydrophobic helix (TM1, residues 1–26), an α2-containing region (α2, 27–73), and a cysteine-rich C-terminal domain (CTD, 74–131; Figure 3A). Using an 18-residue sliding window and the Eisenberg hydrophobicity scale,^34^ we assessed mean hydrophobicity (H) and hydrophobic moment (μH), which reflects the segregation of hydrophobic and polar residues around a helix (Figures 3B–3D). The TM1 core (residues 9–26) was strongly hydrophobic but weakly amphipathic (H = 0.687, μH = 0.202). α2 contained a prominent amphipathic segment (47–64; μH = 0.494, H = −0.024), and the CTD contained another amphipathic segment (82–99; μH = 0.402, H = −0.172) within an otherwise acidic region. TM1 also contains two GxxxG motifs (G10–G14 and G15–G19) and a GxxG motif (G19–G22) in two candidate helix-packing regions (Figure 3C). Such motifs can facilitate transmembrane helix association,^35,36^ suggesting possible interfaces for FezA self-association or FezAB interaction. The model and sequence analyses guide our construct design but do not establish membrane insertion or molecular interactions.

**Figure 3.**
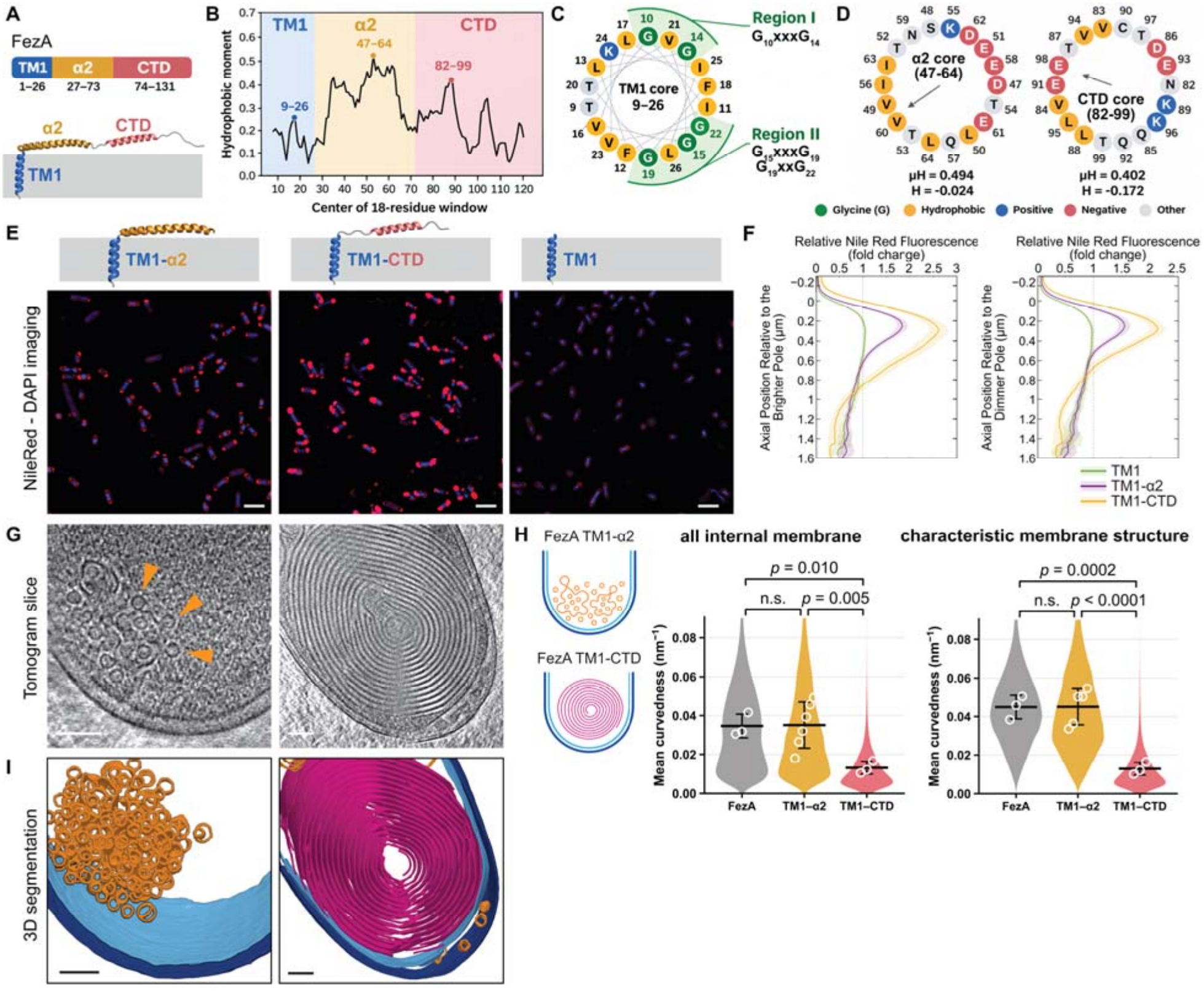
FezA domain composition biases membrane architecture and curvedness. (A) FezA region map and predicted structure (TM1, residues 1–26; α2, 27–73; CTD, 74–131). (B) Sliding-window hydrophobic moment (18 residues, one-residue step) calculated using the Eisenberg normalized consensus hydrophobicity scale. (C) Helical wheel of the TM1 core (9–26), highlighting glycine-based motifs and candidate packing regions. (D) Helical wheels of α2 (47–64; μH = 0.494, H = −0.024) and CTD (82–99; μH = 0.402, H = −0.172); arrows indicate calculated hydrophobic moment directions. H denotes mean hydrophobicity. (E) Construct models and Nile Red/DAPI fields for TM1–α2, TM1–CTD and TM1. (F) Mean axial Nile Red profiles. (G) Representative cryo-ET slices of TM1–α2 and TM1–CTD; arrowheads indicate vesicle-like profiles. (H) Morphological schematics and curvedness distributions for all internal membranes (left) and characteristic vesicles or whorl layers (right) in FezA-, TM1–α2- and TM1– CTD-expressing cells. Violin widths represent surface-area distributions; dots and bars indicate tomogram means and group mean ± SD, respectively. Pairwise *p* values are indicated; n.s., not significant. One-way ANOVA on log-transformed tomogram means with Tukey–Kramer post hoc tests; n = 3, 6 and 3 tomograms (all internal membranes) and 3, 5 and 3 (characteristic structures) for FezA, TM1–α2 and TM1–CTD, respectively. (I) Corresponding 3D segmentations of TM1–α2- and TM1–CTD-expressing cells. Scale bars: 3 μm (E) and 100 nm (G and I). In H, FezA versus TM1–CTD: *p* = 0.010 (all internal membranes) and *p* = 0.0002 (characteristic structures); TM1–α2 versus TM1–CTD: *p* = 0.005 and *p* < 0.0001, respectively; FezA versus TM1–α2: n.s. in both analyses.

To assess the contributions of α2 and CTD, we expressed TM1 alone in *E. coli* or linked it to the α2-containing region or the CTD (TM1–α2 and TM1–CTD). TM1 alone showed predominantly peripheral Nile Red staining, whereas both extended constructs exhibited polar enrichment (Figures 3E and 3F; see Figure S3 for the accompanying GFP channel). Cryo-ET revealed clustered vesicle-like and irregular membranes in TM1–α2-expressing cells, including larger profiles with budding-like protrusions (Figures 3G and 3I; Video S5). By contrast, TM1–CTD produced extensive multilamellar whorls with occasional smaller profiles (Figures 3G and 3I; Video S6). Thus, α2 is not necessary for every form of FezA-associated membrane remodeling; instead, the composition of regions linked to the same TM1 segment strongly influences membrane architecture.

The curvedness of all internal membranes was lower for TM1–CTD than for FezA (*p* = 0.010) or TM1–α2 (*p* = 0.005), whereas no difference was detected between FezA and TM1–α2 (Figure 3H, left). The same pattern was observed when analysis was restricted to characteristic vesicles or whorl layers (FezA versus TM1–CTD, *p* = 0.0002; TM1–α2 versus TM1–CTD, *p* < 0.0001; Figure 3H, right). Vesicles generated by TM1–α2 nevertheless had a lower curvedness distribution than those generated by FezAB coexpression (Figure S6D). These results link the α2-containing region to pronounced local bending and TM1–CTD to weakly curved multilamellar organization. TM1–α2 recapitulates much of the local bending associated with full-length FezA, but not the full geometric characteristics of FezAB-induced vesicles.

### FezA C-terminal reporter exposure in *E. coli* is sensitive to flanking charges

The distinct remodeling phenotypes observed upon expression of variant forms of FezA raised the question of which side of the membrane the α2 and CTD regions occupy. In FezA, the hydrophobic stretch (residues 10–23) is flanked by basic residues on both sides; the nominal charges of the N- and C-terminal flanks are +3 and +2, respectively (Figure 4A). Topology predictors gave conflicting results, including opposite transmembrane orientations, a cleavable signal peptide, or no transmembrane helix (Figure 4B; Figure S7).^37–39^ We therefore tested C-terminal exposure in *E. coli* using alkaline phosphatase (PhoA), whose folding and activity are favored in the oxidizing periplasm.^40^ FezA–PhoA activity was higher than that of the ExbB–PhoA and blank-vector controls (Figure 4E), supporting periplasmic exposure of at least a fraction of the reporter fusion. If TM1 remains membrane-spanning, this is consistent with an N-in/C-out orientation (Figure 4C). The assay does not exclude a cytoplasm-facing population or establish the topology of untagged FezA.

**Figure 4.**
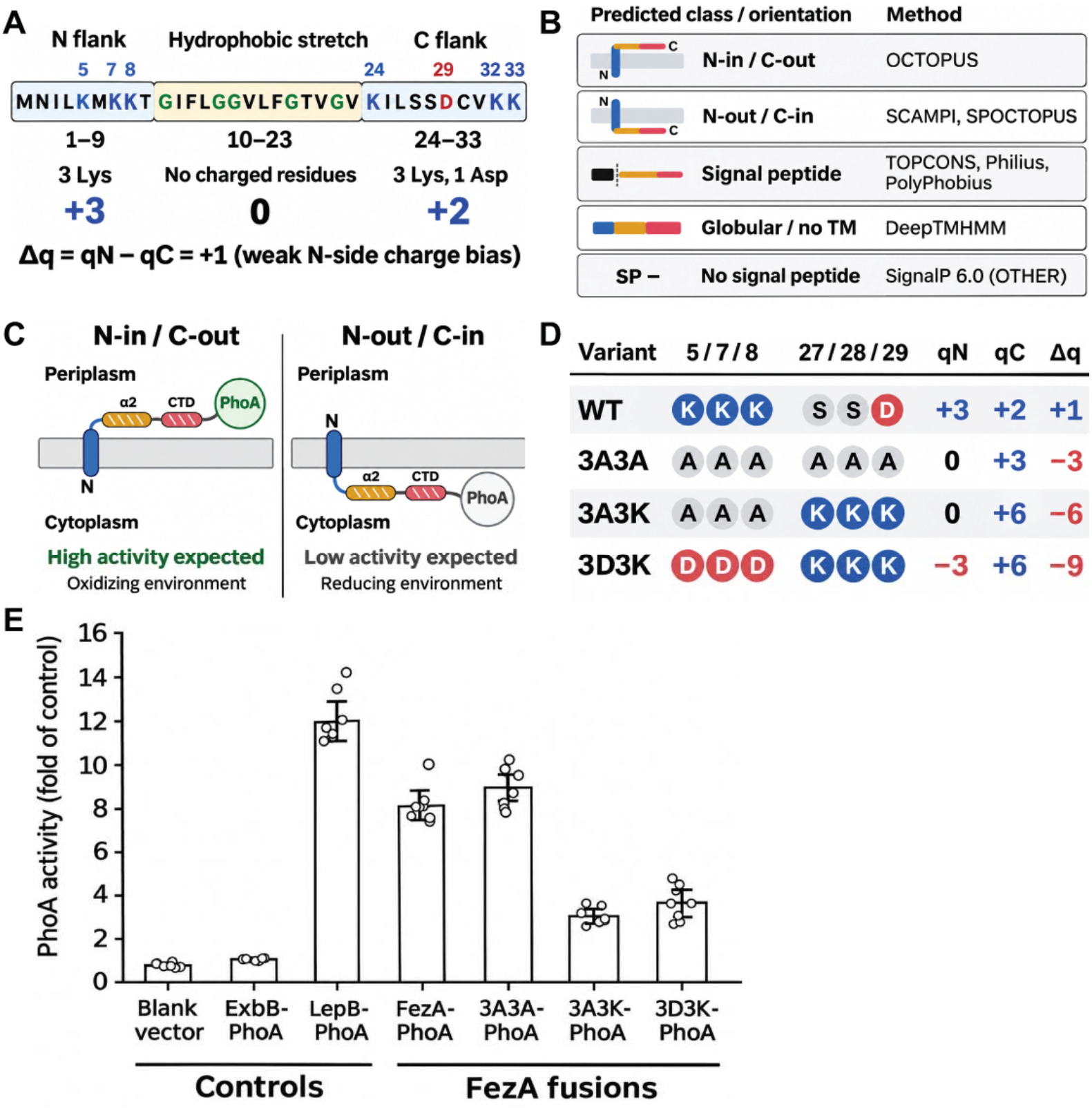
FezA C-terminal reporter exposure and charge sensitivity in *E. coli*. (A) Local sequence and nominal side-chain charge distribution around the hydrophobic stretch (residues 10–23). qN and qC represent residues 1–9 and 24–33, respectively; Δq = qN − qC. (B) Summary of conflicting topology and signal-peptide predictions (original outputs in Figure S7). (C) Expected C-terminal PhoA activity for alternative orientations in *E. coli*. (D) Charge substitutions in WT, 3A3A, 3A3K and 3D3K. (E) PhoA activity for blank vector, ExbB–PhoA, LepB–PhoA and FezA fusions. The PhoA assay was performed in three independent biological experiments (n = 3), with three technical replicates per experiment (9 measurements in total). Dots represent individual reporter measurements.

We next substituted the charged and polar residues flanking TM1 (K5/K7/K8 and S27/S28/D29), generating variants with nominal N-minus-C charge differences of +1 (WT), −3 (3A3A), −6 (3A3K) and −9 (3D3K; Figure 4D). PhoA activity remained elevated in 3A3A (approximately ninefold relative to the blank-vector control) but was reduced to approximately three- to four-fold in 3A3K and 3D3K (Figure 4E). This pattern is compatible with the influence of flanking charges on membrane topology,^41–43^ although the 3A3A result indicates that charge difference alone is insufficient to predict reporter exposure. Reduced activity could also reflect changes in expression, stability, processing or folding rather than an inversion of topology. Together, these results support periplasmic exposure of at least a fraction of the FezA C-terminal reporter in *E. coli*, with reporter activity sensitive to local flanking charges. If this orientation is adopted by remodeling-active FezA, the downstream regions could act from the lumen-facing side of inward membrane invaginations. This contrasts with the cytoplasmic exposure of the FezA C-terminal region reported in native *C. difficile* by Ferrara et al. (accompanying manuscript); the topology of untagged FezA in *E. coli* remains unresolved.

### Membrane attachment context influences FezA-dependent architecture

The PhoA results prompted us to ask whether membrane remodeling requires TM1 or can occur with an alternative membrane-targeting sequence. TM1 was replaced with an NlpA-derived lipoprotein-targeting sequence designed to expose downstream regions on the noncytoplasmic membrane face.^44,45^ The resulting constructs are termed C–α2–CTD, C–α2, and C–CTD (Figure 5A), with C denoting the intended lipid attachment through a cysteine. Both α2-containing constructs exhibited pronounced polar Nile Red enrichment, whereas C–CTD showed weaker enrichment (Figures 5A and 5B; see Figure S3 for the accompanying GFP channel). Cryo-ET revealed multilamellar whorls in C–α2–CTD-expressing cells and elongated tubules in C–α2-expressing cells (Figures 5C and 5E; Videos S7 and S8). Three-dimensional inspection distinguished tubules from vesicles that appear similar in single tomographic slices. Thus, the α2-containing region can support extensive membrane remodeling without the native TM1 segment, but its architectural output depends on the attachment context and the presence of CTD. Lipidation of the C constructs was not directly verified.

**Figure 5.**
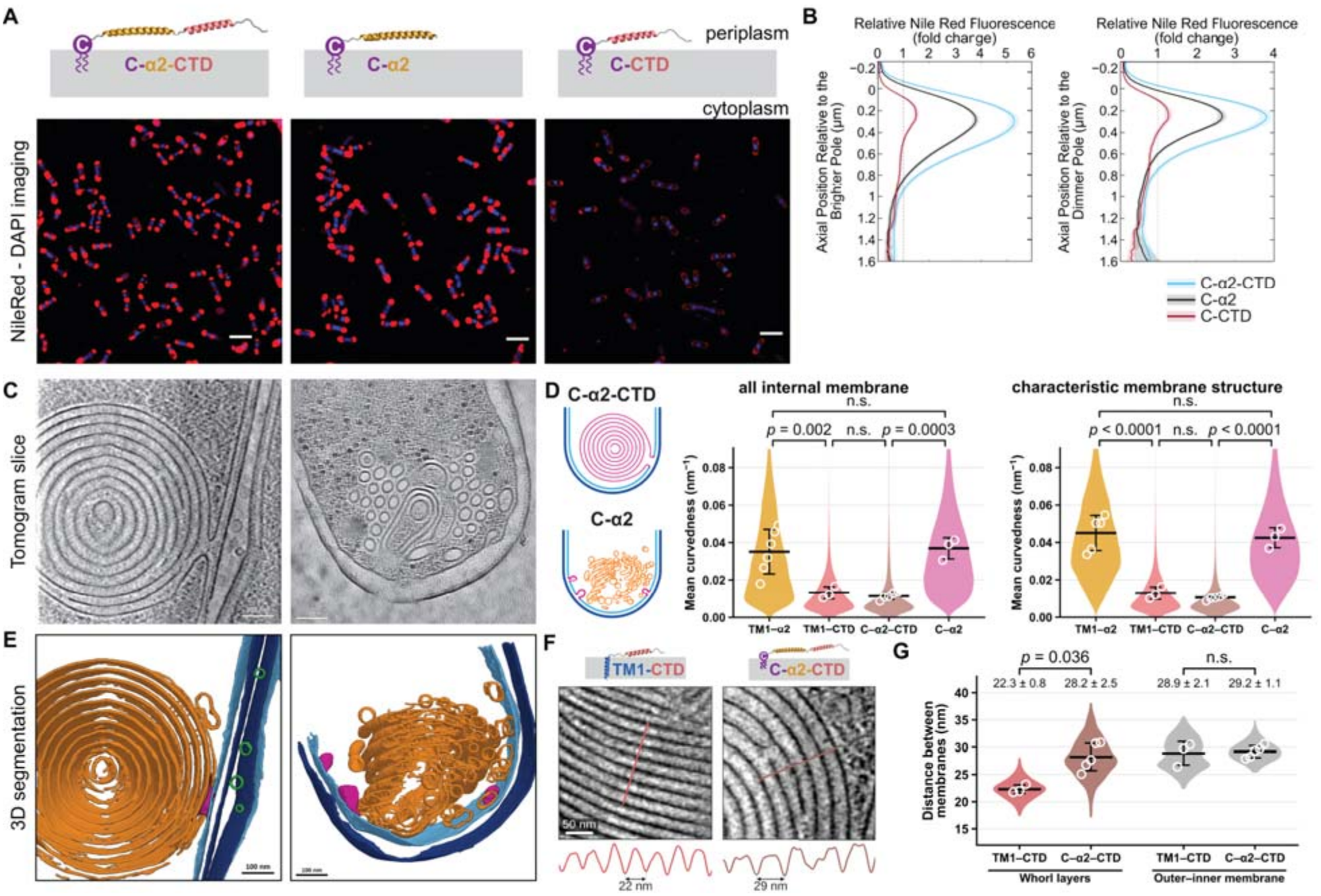
Alternative membrane targeting changes FezA-dependent geometry and multilamellar spacing. (A) Intended periplasm-facing lipid-anchor designs and representative Nile Red/DAPI fields for C–α2–CTD, C–α2 and C–CTD. (B) Mean axial Nile Red profiles. (C) Representative tomogram slices for C–α2–CTD and C–α2. Vesicles between neighboring cells in C–α2–CTD lie outside the cell envelope and are not intraperiplasmic. (D) Morphological schematics and curvedness distributions of all internal membranes (left) and characteristic vesicles, whorl layers or tubules (right) for TM1–α2, TM1–CTD, C–α2–CTD and C–α2. Dots, tomogram-level area-weighted means; bars, group mean ± SD. One-way ANOVA on log-transformed tomogram means with Tukey–Kramer post hoc tests; n = 6, 3, 5 and 3 tomograms (all internal membranes) and 5, 3, 5 and 3 (characteristic structures) for TM1–α2, TM1–CTD, C–α2–CTD and C–α2, respectively. Pairwise *p* values are indicated; n.s., not significant. Scale bars as indicated. (E) Representative 3D segmentations; green objects in the C–α2–CTD view identify vesicles between neighboring cells, not intraperiplasmic vesicles. (F) Representative line-density profiles across TM1–CTD and C–α2–CTD whorls. (G) Interlamellar and cell envelope spacing, measured in the same cells. Violin widths pool local measurements with equal weighting of tomograms; points denote tomogram medians; annotations are mean ± SD (n = 3 and 5, respectively). Whorl spacing, 22.3 ± 0.8 versus 28.2 ± 2.5 nm (*p* = 0.036); envelope spacing, 28.9 ± 2.1 versus 29.2 ± 1.1 nm (*p* = 1.00); two-sided exact Mann–Whitney U tests, unadjusted. Scale bars: 3 μm (A); 100 nm (C and F); and 50 nm (D). In D, TM1–α2 versus TM1–CTD: *p* = 0.002 (all internal membranes) and *p* < 0.0001 (characteristic structures); C–α2 versus C–α2–CTD: *p* = 0.0003 and *p* < 0.0001, respectively. TM1–α2 versus C–α2 and TM1–CTD versus C–α2–CTD: n.s. in both analyses.

An inner-membrane-connected remodeling site in a C–α2–CTD cell suggests that a multilamellar whorl can remain continuous with the cell envelope through a localized opening (Figure S8). Multiple inner-membrane invaginations were also observed in C–α2-expressing cells. The lumens of several vesicular and tubular structures exhibited relatively homogeneous contrast resembling that of the periplasm rather than the surrounding granular cytoplasm. Together with the budding-like profiles in Figure 1I, these observations suggest a common inward-remodeling origin for diverse internal membrane architectures, potentially enclosing periplasmic material, although lumen composition was not directly established.

We compared the curvedness of native TM1-containing and lipid-targeted constructs (Figure 5D). Across all internal membranes, TM1–α2 had higher curvedness than TM1–CTD (*p* = 0.002), and C–α2 had higher curvedness than C–α2–CTD (*p* = 0.0003). Both differences persisted in the characteristic-structure analysis (both *p* < 0.0001). No difference was detected between the two α2-containing constructs lacking CTD or between the two whorl-forming constructs. Notably, TM1–α2 vesicle-like membranes and C–α2 tubules had overlapping curvedness distributions despite their different shapes. These comparisons separate two effects of molecular composition: adding CTD to C–α2 redirects the architectural output toward weakly curved membranes, whereas changing the α2 attachment context alters membrane geometry without a detectable change in mean curvedness. We examine the geometric basis of the latter distinction in Figure 6.

**Figure 6.**
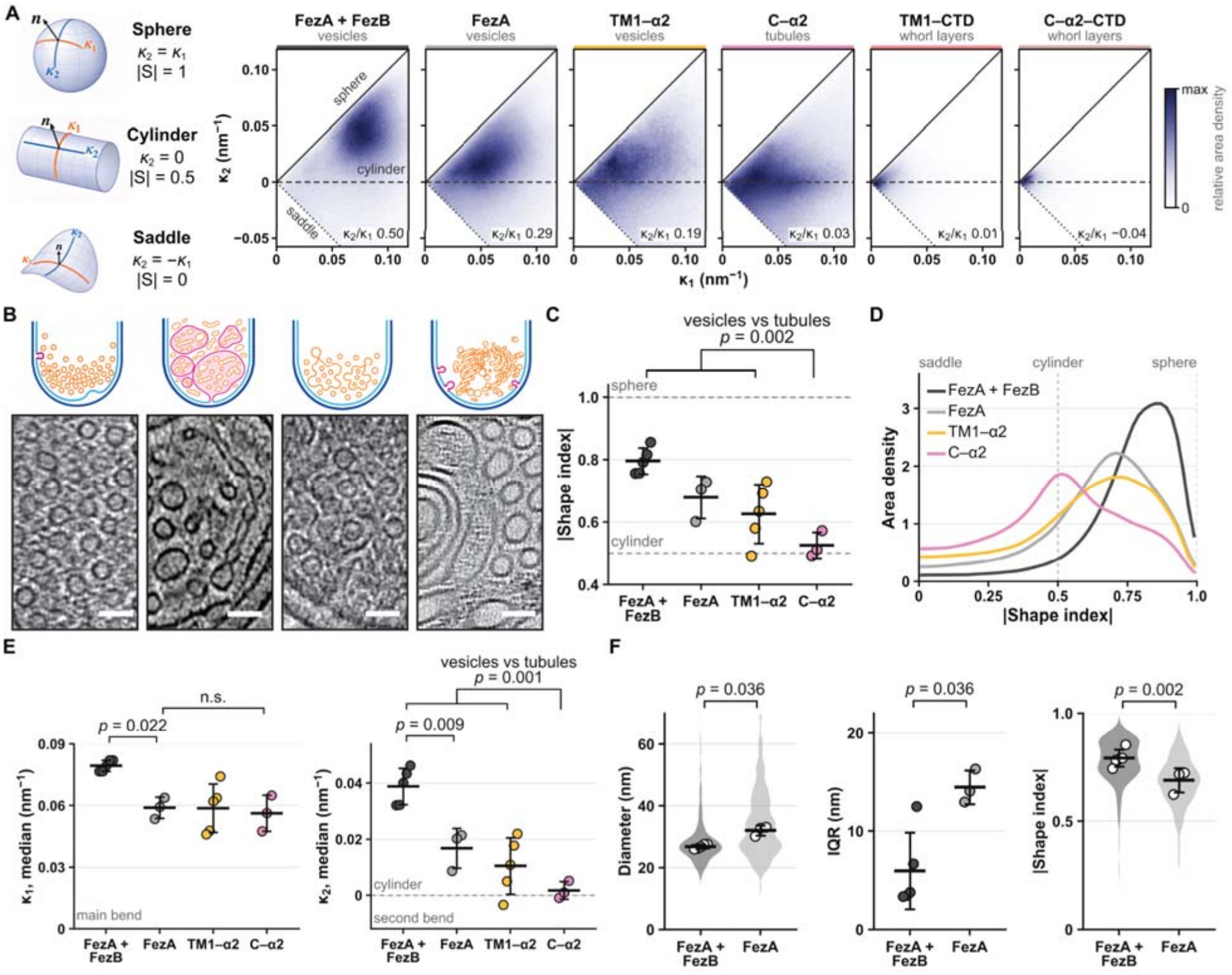
Principal-curvature analysis distinguishes membrane bending magnitude from local membrane geometry. (A) Schematic reference geometries (sphere, cylinder and symmetric saddle) and joint principal-curvature distributions of characteristic membrane structures for the six conditions. κ_1_ denotes the dominant principal curvature, represented as positive, and κ_2_ denotes the other curvature signed relative to κ_1_. Solid diagonal, ideal sphere; horizontal dashed line, ideal cylinder; dotted diagonal, symmetric saddle. Color intensity denotes relative membrane area density; annotated values summarize the tomogram-level area-weighted median κ_2_/κ_1_ ratios. (B) Representative architectural schematics and tomographic slices, from left to right: FezAB, FezA, TM1–α2 and C–α2. (C) Absolute shape index (|S|) for characteristic vesicles and tubules. Dashed lines indicate ideal spherical (1) and cylindrical (0.5) geometries. (D) Area-weighted shape-index distributions of characteristic membranes in the four vesicle- or tubule-forming conditions. (E) Median κ_1_ and κ_2_ for the four conditions. The horizontal dashed line at κ_2_ = 0 denotes the cylindrical reference. (F) Mid-membrane xy diameter, within-tomogram size spread (interquartile range, IQR), and per-vesicle |S| for FezAB versus FezA. In (C) and (E), dots denote individual tomograms and bars denote mean ± SD (n = 5, 3, 5 and 3 for FezAB, FezA, TM1–α2 and C–α2, respectively). In (F), violins pool vesicles with equal weighting of tomograms, and dots denote tomogram-level values; the per-vesicle shape-index model includes 1,154 vesicles. *p* values: (C) and the vesicle-versus-tubule comparison in (E), planned contrast within one-way ANOVA; remaining comparisons in (E), Tukey–Kramer post hoc tests; diameter and IQR in (F), two-sided exact Mann–Whitney U tests; per-vesicle |S| in (F), linear mixed model with tomogram as a random effect. n.s., not significant. See Figure S9 for additional shape-resolved analysis. Scale bars: 50 nm (B). In C, vesicle-forming versus tubule-forming conditions: *p* = 0.002. In E, FezAB versus FezA: *p* = 0.022 (κ_1_) and *p* = 0.009 (κ_2_); κ_1_ comparison among FezA, TM1–α2 and C–α2: n.s.; grouped vesicle-versus-tubule contrast for κ_2_: *p* = 0.001. In F, diameter and IQR: *p* = 0.036 each; per-vesicle |S|: *p* = 0.002.

### Multilamellar whorls exhibit construct-dependent membrane spacing

TM1–CTD and C–α2–CTD generated similarly weakly curved membrane layers, raising the question of whether their higher-order organization was also comparable. Center-to-center distances between adjacent whorl layers (interlamellar spacing) were measured perpendicular to the local membrane surface in three TM1–CTD and five C–α2–CTD tomograms. The distances between the outer membrane (OM) and inner membrane (IM) of the same cells (cell envelope spacing) served as an internal reference (Figures 5F and 5G). Whorl layers were more closely spaced in TM1–CTD (22.3 ± 0.8 nm) than in C–α2–CTD (28.2 ± 2.5 nm; mean ± SD of tomogram medians; *p* = 0.036; Figure 5G), whereas outer-to-inner membrane distances were 28.9 ± 2.1 and 29.2 ± 1.1 nm, respectively. The difference in interlamellar spacing was therefore not accompanied by a detectable difference in envelope spacing. Because these constructs differ in both the N-terminal targeting sequence and the presence of α2, the spacing difference cannot be assigned to either element alone. Nevertheless, the results reveal that construct composition can influence the organization of adjacent membranes even when their local bending magnitudes are similar, identifying intermembrane spacing as an additional architectural property.

### Principal curvatures distinguish bending magnitude from membrane geometry

The curvedness comparisons across all six membrane-remodeling conditions revealed two broad classes: low-curvature whorl layers and more highly curved vesicular or tubular membranes (Figure S6). To understand why membranes of similar curvedness can nevertheless adopt distinct shapes, we examined their two principal curvatures, which describe bending along perpendicular directions on a local surface. We defined κ_1_ as the curvature of greater absolute magnitude, represented as positive, and κ_2_ as the other curvature signed relative to κ_1_ (Figure 6A). For a sphere, the two curvatures are equal; for a cylinder, only one is nonzero; and for a saddle, they have opposite signs. Curvedness combines the magnitudes of both and therefore cannot distinguish these geometries on its own.^32,46^ Quantifying the two principal curvatures separately allows us to examine how bending is distributed between directions in the reconstructed membranes.

Joint distributions of κ_1_ and κ_2_ distinguished more sphere-like from more cylinder-like local geometry (Figure 6A), consistent with the representative tomographic slices and architectural schematics (Figure 6B). The summary κ_2_/κ_1_ ratio decreased from 0.50 for FezAB coexpression to 0.29 for FezA, 0.19 for TM1–α2, and 0.03 for C–α2. Whorl-layer distributions were concentrated near the origin. We also calculated the absolute shape index (|S|), a scale-independent measure of local membrane geometry with values of 1 for an ideal sphere, 0.5 for a cylinder, and 0 for a symmetric saddle;^32^ it is not a measure of whole-object sphericity. FezAB coexpression exhibited the highest values, FezA and TM1–α2 were intermediate, and C–α2 approached the cylindrical reference (Figures 6C and 6D; Figure S9A). A grouped contrast of the three vesicle-forming conditions against C–α2 yielded *p* = 0.002 for |S|. Whereas κ_1_ was not detectably different among FezA, TM1–α2, and C–α2, κ_2_ decreased toward zero in C–α2 (Figure 6E; grouped vesicle-versus-tubule contrast, *p* = 0.001 for κ_2_). Both principal curvatures were higher in FezAB coexpression than in FezA alone (*p* = 0.022 for κ_1_ and *p* = 0.009 for κ_2_). Thus, the distribution of bending between principal directions, particularly the contribution of κ_2_, distinguishes vesicular and tubular geometries with overlapping curvedness. The grouped contrast does not establish a significant difference for every individual construct pair.

We next asked how FezAB coexpression affects vesicle size and local shape (Figure 6F). Coexpression was associated with smaller xy diameters, a narrower within-tomogram diameter interquartile range (both *p* = 0.036), and a higher per-vesicle shape index (*p* = 0.002). Deviation of the shape index from unity may reflect intrinsic variations in local vesicle geometry as well as uncertainties associated with the missing wedge, membrane segmentation, and curvature estimation.^46,47^ The fraction of characteristic membrane area assigned to discrete vesicles tended to increase, while saddle-like area tended to decrease (both *p* = 0.07; Figures S9B and S9C); these trends are consistent with, but do not establish, increased vesicle individualization. The distribution of membrane area among sphere-like, cylinder-like, and saddle-like classes further illustrates the geometry differences (Figure S9D). Together with the increases in both principal curvatures, these results identify an additional architectural contribution of FezAB coexpression: it narrows the size distribution of FezA-induced vesicles and favors more sphere-like local geometry.

Plotting characteristic-structure curvedness against absolute shape index places the construct-dependent phenotypes in a common geometric framework (Figure 7A). FezA, TM1–α2, and C–α2 occupy overlapping ranges of bending magnitude but differ in local shape, whereas FezAB coexpression shifts vesicular membranes toward greater curvedness and more sphere-like geometry. Whorl layers occupy a separate low-curvature regime and have construct-dependent interlayer spacing (Figure 5G). Thus, bending magnitude, directional geometry, intermembrane organization, and compartment uniformity offer complementary descriptions of membrane architecture.

**Figure 7.**
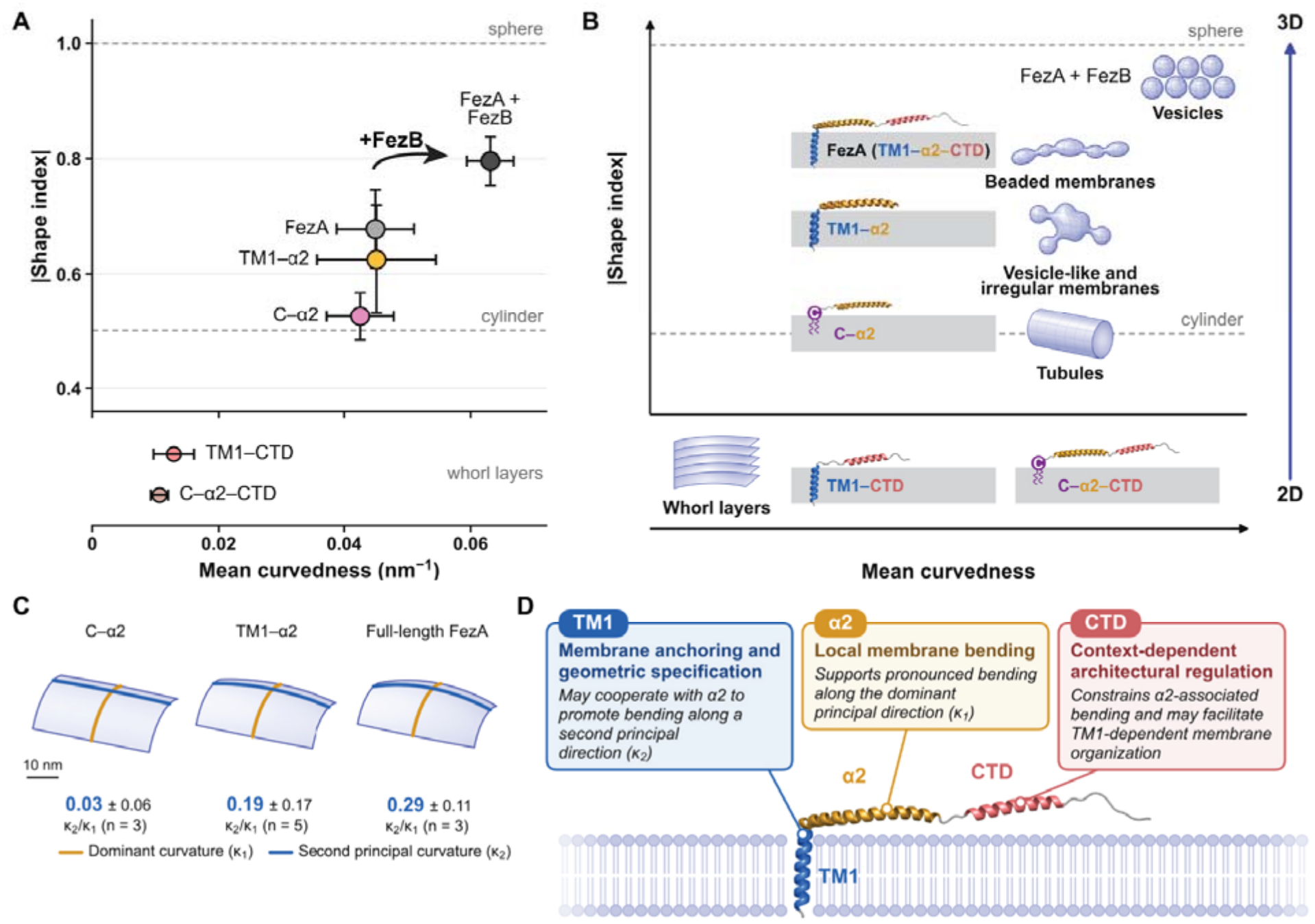
Combinatorial specification of membrane architecture: from quasi-planar organization to three-dimensional compartmentalization. (A) Architectural landscape defined by characteristic-structure mean curvedness and absolute shape index (|S|). The arrow indicates the shift associated with FezAB coexpression, not a kinetic trajectory. Whorl layers are plotted separately at low curvedness without assignment of a summary shape index. Symbols and error bars summarize tomogram-level measurements (mean ± SD; n = 5, 3, 5, 3, 3 and 5 for FezAB, FezA, TM1–α2, C–α2, TM1–CTD and C–α2–CTD, respectively). (B) Conceptual spectrum of representative construct-associated architectures, from quasi-planar whorl layers to cylindrical tubules, vesicle-like and irregular membranes, interconnected and beaded membranes, and discrete vesicles. Positions are illustrative, not additional quantitative measurements; the constructs can generate multiple forms. The 2D–3D annotation denotes the contrast between locally quasi-planar organization and three-dimensional compartmentalization, not a change in intrinsic surface dimensionality or an established transformation pathway. (C) Illustrative patches depicting comparable dominant bending and differing relative second principal curvature. Dominant curvature (κ_1_) and second principal curvature (κ_2_) are the main and second bend of Figure 6E. Values are mean ± SD of tomogram-level area-weighted medians of the local κ_2_/κ_1_ ratio (n = 3, 5 and 3 for C–α2, TM1–α2 and FezA, respectively); comparisons are descriptive (see Figure 6E for statistical contrasts). Colored curves identify principal directions rather than molecular orientations. Scale bar, 10 nm (schematic reference). (D) Proposed model. TM1, membrane anchoring and geometric specification: in cooperation with α2 it may promote the contribution of the second principal curvature (κ_2_). α2, local membrane bending: it supports high dominant curvature (κ_1_). CTD, curvature constraint and intermembrane organization: it may constrain α2-associated bending and influence higher-order membrane organization. The assignments are context dependent: full-length FezA carries the CTD and retains highly curved membranes, so the constraint is evident in the lipid-targeted series (C–α2 versus C–α2–CTD) rather than in every construct. FezB-associated architectural refinement is summarized in A and B. The illustrated molecular configuration does not establish native topology, direct curvature generation, intermembrane bridging or a specific molecular mechanism. See Figure S10 for additional construct and remodeling schematics.

### Combinatorial molecular activities specify an architectural spectrum

Figure 7B integrates our molecular perturbations and quantitative geometry into an architectural spectrum. The two whorl-forming constructs, TM1–CTD and C–α2–CTD, favor weakly curved, apposed membrane layers; C–α2 favors cylindrical tubules; TM1–α2 generates vesicle-like and irregular membranes; full-length FezA also generates interconnected and beaded membranes; and FezAB coexpression favors smaller, more uniform vesicles. The descriptive κ_2_/κ_1_ ratio increases across C–α2, TM1–α2, and full-length FezA (0.03 ± 0.06, 0.19 ± 0.17, and 0.29 ± 0.11, respectively; mean ± SD of tomogram-level area-weighted medians; Figure 7C). This trend, together with the grouped vesicle-versus-tubule contrast in Figure 6E, suggests that the TM1 attachment context favors a contribution from bending along the second principal direction. The spectrum illustrates how combinations of a few protein regions and a partner protein can yield architectures ranging from quasi-planar membrane organization to three-dimensional compartmentalization; it represents alternative outcomes, not successive intermediates in a demonstrated pathway.

The construct comparisons also reveal that molecular contributions need not be additive. Adding CTD to C–α2 redirects highly curved tubules toward weakly curved multilamellar whorls (Figure 5D), reducing characteristic-structure mean curvedness from 0.043 to 0.011 nm^-1^. Because these constructs retain the same designed attachment sequence and α2-containing region, the comparison identifies the addition of CTD as a determinant of this change in phenotype. It suggests that CTD can constrain or redirect α2-associated bending in this context rather than simply contributing additional curvature.

Conversely, TM1–CTD forms multilamellar whorls without α2, whereas TM1 alone and C–CTD show relatively weak Nile Red enrichment under the conditions tested (Figures 3E and 5A). This suggests that CTD may also facilitate membrane remodeling in the TM1 context. Full-length FezA retains highly curved membranes despite containing CTD, further indicating that CTD is not a universal curvature suppressor. Together, the comparisons suggest that CTD contributes to higher-order membrane organization and has context-dependent effects on bending.

These findings support a working model in which the α2-containing region provides a major local bending activity, while TM1 supplies a membrane attachment context that may cooperate with α2 to increase the contribution of the second principal curvature (κ_2_). The CTD can constrain α2-associated curvature and influence higher-order membrane organization, whereas FezAB coexpression promotes vesicle uniformity and more sphere-like geometry (Figure 7D; Figure S10). These assignments are functional hypotheses derived from construct-associated geometry, not direct measurements of the curvature fields or assembly structures of individual protein elements. The model illustrates how cooperative and potentially opposing activities within a compact molecular system can collectively specify membrane architecture.

## DISCUSSION

The architecture of an organelle depends not only on the magnitude of membrane bending but also on its directionality, membrane connectivity, the spatial organization of neighboring membranes, and the precision of compartment size and shape. Our study uses the 131-residue FezA protein and its partner FezB to dissect how a compact molecular system can generate diverse architectures and promote structural precision. The resulting architectural spectrum illustrates how molecular elements regulate the magnitude and directionality of membrane bending, intermembrane organization, and the size, shape, and uniformity of membrane-bound compartments. A key advance is the ability to link these distinct geometric properties to defined combinations of protein regions in a common cellular background. This provides a reductionist example of how simple, familiar molecular elements may collectively give rise to complex membrane morphologies.

### Directional bending and context-dependent molecular organization

Theoretical studies of N-BAR-mediated remodeling predict distinct outcomes for anisotropic and isotropic spontaneous-curvature fields,^21^ while studies of BAR-domain proteins and COPII coats demonstrate how protein organization and helix alignment influence membrane geometry.^22,23^ ER-shaping proteins likewise use membrane-embedded and amphipathic elements cooperatively.^18^ Our results complement these studies by showing how changing the attachment context of an α2-containing region can alter realized membrane geometry despite overlapping bending magnitudes. The distinction suggests that a membrane attachment element may contribute to architectural specification, potentially by changing the orientation, packing, or collective organization of the associated remodeling region. Our measurements describe the resulting surfaces rather than the spontaneous curvature of individual protein assemblies, and the proposed directional contributions of TM1 and α2 remain to be tested directly.

Protein assembly provides a plausible link between short sequence features and membrane geometry. TM1 contains glycine-rich motifs that may facilitate transmembrane helix packing,^35,36^ thereby contributing to FezA oligomerization and FezA–FezB interactions. In native *C. difficile*, Ferrara *et al.* detect FezA self-association and FezA–FezB association; substitution of G14 and G15 produces convoluted, branched, and tubular membranes despite retention of detectable higher-order FezA assemblies, although FezA and FezB abundance also decreases. The observations raise the possibility that the arrangement or dynamics of assemblies, as well as their abundance, influence geometry. Glycine-rich motifs in the mitochondrial crista-junction protein Mic10 provide a precedent for linking transmembrane helix association to membrane bending.^48,49^ Importantly, FezA contains additional architectural determinants: the CTD redirects α2-associated bending in the lipid-targeted context and is associated with whorl multilamellar organization. Studies of ER stacking and disordered regions in other membrane-remodeling proteins illustrate how weak protein interactions and crowding can influence intermembrane organization or even favor opposing curvature outcomes.^17,50,51^ These precedents suggest candidate mechanisms for CTD-dependent organization, including changes in intermolecular interactions, membrane association, or assembly. Direct measurements of FezA assembly geometry and spatial variations in local protein density will help establish how these molecular elements cooperate with or oppose one another.

### Protein cooperation links membrane architecture and organelle function

FezB illustrates a potential connection between organelle architecture and function. Membrane transport proteins can contribute to architecture through diverse mechanisms: P4-ATPases promote bending through lipid asymmetry,^11,14^ mitochondrial F_1_F_o_-ATP synthase dimers directly bend membranes through supramolecular organization,^12,13^ and the magnetosome transporter MamB promotes membrane invagination independently of its transport activity.^15^ The related copper-transporting P_1B_-type ATPase CopA^52,53^ forms dimeric helical crystals in curved membrane tubules upon in vitro reconstitution,^54^ although this does not establish a physiological membrane-shaping role. FezB might similarly influence curvature through its membrane-embedded structure or assembly, or indirectly by modifying FezA organization, lipid properties, or transport-dependent conformational changes. Neither the native deletion experiment nor our heterologous coexpression experiment establishes whether the architectural effect requires FezB catalytic activity. Comparing catalytically inactive and wild-type FezB at comparable abundance and membrane localization will help distinguish these possibilities.

More broadly, proteins associated with organelle-specific biochemical functions may also contribute to the architecture of those organelles. The effects of FezB on local geometry and vesicle uniformity, together with its role in iron accumulation in native ferrosomes, illustrate how a compact protein system could coordinate membrane morphogenesis with functional specialization. Whether these activities are mechanistically coupled in native ferrosomes remains an open question.

### Membrane topology and remodeling orientation

Membrane orientation offers another potential layer of geometric regulation. The inward invaginations in *E. coli*, the similarly low electron densities of their lumens and the periplasm, together with the PhoA reporter results, are consistent with a population of FezA exposing its downstream regions to the lumen-facing side of inward buds. If remodeling-active FezA adopts this orientation, simple shallow insertion of an amphipathic helix into the protein-bearing leaflet would not readily explain inward bending; cooperative assembly, scaffolding, or lipid redistribution could contribute. I-BAR proteins provide a precedent for bending away from the protein-bearing surface.^4^ In contrast, proteinase K protection and proteomic analyses in the accompanying study place the FezA C-terminal region on the cytoplasmic side of the cytoplasmic membrane and the external surface of isolated ferrosomes in *C. difficile*. These observations support a cytoplasm-facing configuration in the native system, but the corresponding orientation of remodeling-active FezA in *E. coli* is not established.

Rare outward deformations (Figures 1F, 1G, and 1I; Video S1) and periplasmic vesicle-like profiles (Figures 3G and 3I; Video S6) occurred with TM1-containing constructs. Comparable intraperiplasmic profiles were not identified in the examined lipid-targeted reconstructions. These observations motivate tests of whether different FezA populations adopt alternative orientations or assembly states. Membrane lipid composition can influence protein topology,^41–43^ and *C. difficile* has a distinct membrane lipid composition.^55^ Host-dependent insertion, effects of the reporter fusion, or heterogeneous protein populations may explain the difference between the reporter and native measurements. The orientation illustrated in Figure 7D and Figure S10 is therefore a working configuration for the heterologous system, not a determination of native topology. Defining the molecular organization and sidedness of FezA will help establish how membrane orientation and protein assembly cooperate to determine the direction of deformation.

### From a bacterial protein to general principles of membrane architecture

The FezA system suggests how small molecular features can influence architecture over much larger spatial scales. Short sequence motifs comprising only a few residues may, through higher-order assembly, tune protein packing and collective membrane-shaping activities. The combination of a membrane-spanning segment and an amphipathic-helix-containing region provides a compact example of how familiar structural elements can favor distinct membrane geometries; additional regions and partner proteins further diversify or refine these outcomes. Given the widespread occurrence of such elements in membrane-associated proteins, similar combinatorial strategies may operate in diverse biological systems. This possibility complements established mechanisms of membrane remodeling and provides a conceptual basis for the rational design of membrane-bound compartments.

These findings also offer an evolutionary perspective on intracellular compartmentalization. Bacterial PspA and Vipp1 share an ancient evolutionary origin with ESCRT-III,^24,25^ and studies of Asgard archaeal ESCRT-III suggest that fundamental membrane-remodeling activities now distributed among multiple eukaryotic paralogs were already present in a two-component system.^56^ Whereas ESCRT-III proteins primarily remodel membranes through the collective organization of membrane-associated filaments,^5,24–26^ FezA combines a transmembrane helix with an amphipathic-helix-containing region. Our findings raise the possibility that interactions within the lipid bilayer and at the membrane surface cooperate to specify membrane geometry, representing a potentially distinct molecular implementation of shared membrane-shaping principles. The architectural versatility of FezA further illustrates how the combination and modification of relatively simple molecular elements can generate diverse membrane architectures, from quasi-planar layers to three-dimensional compartments. Although no direct evolutionary relationship between FezA and eukaryotic membrane-remodeling machinery has been established, such combinatorial strategies may have provided early cells with a means to diversify intracellular membrane organization before the emergence of elaborate organelle machinery, offering insights into how molecular simplicity can give rise to cellular complexity.

### Limitations of the study

Our study uses FezA in *E. coli* to dissect membrane architecture rather than reconstruct the physiological function of native ferrosomes. How the identified molecular elements cooperate in *C. difficile*, including how the native topology relates to the heterologous reporter results and whether FezB-dependent architectural effects require catalytic activity, remains to be determined. Quantitative characterization of construct abundance, membrane localization, and lipidation,^44,45^ together with reconstitution in defined membranes, will help distinguish intrinsic remodeling activities from host-dependent contributions. Cryo-ET captures structural states rather than transformation dynamics, so apparent connectivity does not establish a sequence of budding or scission events. Connecting the observed architectures to molecular assemblies and dynamic pathways is an important next step.

## RESOURCE AVAILABILITY

See the Resource Availability section within STAR Methods.

## ACKNOWLEDGMENTS

We are grateful to Drs. Christopher V. Wright and Ege Kavalali for insightful discussions. We thank the Vanderbilt Cryo-Electron Microscopy Facility, the Center for Structural Biology Facilities, the CDB and VBI Equipment Resource, the Vanderbilt Cell Imaging Shared Resource, the Vanderbilt Institute of Nanoscale Science and Engineering, and the VUMC Flow Cytometry Shared Resource. We thank James R. McBride (FIB-SEM), Evan Krystofiak (CLEM), and Melissa Chambers, Scott Collier and Mariam Haider (cryo-EM) for technical support. EM data collections were conducted at the Center for Structural Biology Cryo-EM Facility at Vanderbilt University. We acknowledge the use of the Glacios cryo-TEM, which was acquired by NIH award S10 OD030292. This work was supported by Vanderbilt University startup funds to Q.Z and NIH R01AI164587 to E.P.S., NIH DP2 AI184552 (H.P.) and the Searle Scholars Program through a Searle Scholar Award (SSP-2025-109) to H.P.

## AUTHOR CONTRIBUTIONS

Conceptualization, R.S., H.P., E.P.S., Q.Z.; methodology, R.S., Z.M., S.L., L.C., Z.J., Y.W., B.P.B., H.P., E.P.S., Q.Z.; investigation, R.S., Z.M., S.L., L.C., Z.J., Y.W., B.P.B., Q.Z.; cryo-electron tomography data acquisition and reconstruction, R.S., L.C., Q.Z.; three-dimensional segmentation and quantitative membrane morphometry, R.S., Z.M., S.L., L.C., Z.J., Y.W., Q.Z.; molecular cloning, mutagenesis, and membrane topology assays, Z.M., S.L.; formal analysis, R.S., Z.M., S.L., L.C., Z.J., Y.W., B.P.B., Q.Z.; visualization, R.S., S.L., L.C., Z.J., Y.W., Q.Z.; writing – original draft, R.S., Q.Z.; writing – review & editing, R.S., Z.M., S.L., L.C., Z.J., Y.W., B.P.B., H.P., E.P.S., Q.Z.; supervision, Q.Z.; funding acquisition, H.P., E.P.S. and Q.Z. All authors reviewed and approved the final manuscript.

## STAR METHODS

## Key resources table

| **Resource type** | **Identifier** | **Description / details to verify** |
|---|---|---|
| **Recombinant DNA** | pZM68 | FezA and FezB; pETDuet-1-based; this paper |
| **Recombinant DNA** | pZM47 | FezA co-expressed with GFP–FezB; pETDuet-1-based; this paper |
| **Recombinant DNA** | pZM69 | FezB co-expressed with GFP; pETDuet-1-based; this paper |
| **Recombinant DNA** | pZM70 | GFP only; control in PhoA assays pETDuet-1-based; this paper |
| **Recombinant DNA** | pZM71 | FezA co-expressed with GFP; pETDuet-1-based; this paper |
| **Recombinant DNA** | pZM116 | FezA TM1 co-expressed with GFP; pETDuet-1-based; this paper |
| **Recombinant DNA** | pZM117 | FezA TM1–α2 co-expressed with GFP; pETDuet-1-based; this paper |
| **Recombinant DNA** | pZM118 | FezA TM1–CTD co-expressed with GFP; pETDuet-1-based; this paper |
| **Recombinant DNA** | pZM168 | NlpA-C–α2–CTD co-expressed with GFP; pETDuet-1-based; this paper |
| **Recombinant DNA** | pZM169 | NlpA-C–α2 co-expressed with GFP; pETDuet-1-based; this paper |
| **Recombinant DNA** | pZM170 | NlpA-C–CTD co-expressed with GFP; pETDuet-1-based; this paper |
| **Recombinant DNA** | pZM189 | FezA–PhoA; pETDuet-1-based; this paper |
| **Recombinant DNA** | pZM190 | FezA3A3A-PhoA co-expressed with GFP; pETDuet-1-based; this paper |
| **Recombinant DNA** | pZM192 | FezA3A3K-PhoA co-expressed with GFP; this paper |
| **Recombinant DNA** | pZM193 | FezA3D3K-PhoA co-expressed with GFP; this paper |
| **Recombinant DNA** | pZM186 | ExbB-PhoA; this paper |
| **Recombinant DNA** | pZM187 | LepB-PhoA; this paper |
| **Biological samples** | *Escherichia coli* NEB 5-alpha | New England Biolabs; Cat#C2987H; cloning |
| **Biological samples** | *Escherichia coli* BL21(DE3) | New England Biolabs; Cat#C2527H; protein expression |
| **Chemicals** | Nile Red | Sigma-Aldrich; Cat#19123-10MG; working concentration 5 µg/mL |
| **Chemicals** | DAPI | Sigma-Aldrich; Cat#D9564 |
| **Software** | TOPCONS 2.0 | (Tsirigos et al., 2015); https://topcons.net/ |
| **Software** | SignalP 6.0 | (Teufel *et al.*, 2022); https://services.healthtech.dtu.dk/services/SignalP-6.0/ |
| **Software** | DeepTMHMM 1.0 | (Hallgren *et al.*, 2022); https://services.healthtech.dtu.dk/services/DeepTMHMM-1.0/ |
| **Software** | AlphaFold | (Jumper *et al.*, 2021); https://alphafoldserver.com/ |
| **Software** | Tomography 5 | Thermo Fisher Scientific; https://www.thermofisher.com/us/en/home/electron-microscopy/products/software-em-3d-vis/tomography-software.html |
| **Software** | IMOD | (Kremer *et al.*, 1996); https://bio3d.colorado.edu/imod/ |
| **Software** | AreTomo | (Zheng *et al.*, 2022); https://msg.ucsf.edu/software |
| **Software** | IsoNet | (Liu *et al.*, 2022); https://github.com/IsoNet-cryoET/IsoNet |
| **Reagent** | PrimeSTAR GXL Premix (2×) Ver.2 | Takara Bio; Cat#R047A |
| **Reagent** | DpnI | New England Biolabs; Cat#R0176S |
| **Reagent** | rCutSmart Buffer | New England Biolabs; Cat#B6004S |
| **Reagent** | Monarch Spin DNA Gel Extraction Kit | New England Biolabs; Cat#T1120L |
| **Reagent** | NEBuilder HiFi DNA Assembly Master Mix | New England Biolabs; Cat#E2621L |
| **Reagent** | Phosphate-buffered saline (PBS), pH 7.4 | Gibco (Thermo Fisher Scientific); Cat#10010023 (Fisher Cat#10-010-023) |
| **Reagent** | Paraformaldehyde (PFA) | Electron Microscopy Sciences; Cat#15710 |
| **Reagent** | p-Nitrophenyl phosphate disodium salt hexahydrate (pNPP) | EMD Millipore; Cat#4876-1GM |
| **Instrument** | N-SIM super-resolution microscope | Nikon |
| **Instrument** | Vitrobot Mark III plunge freezer | Thermo Fisher Scientific |
| **Instrument** | EMS 100 glow-discharge system | Electron Microscopy Sciences |
| **Instrument** | Helios G3 CX dual-beam FIB–SEM | Thermo Fisher Scientific |
| **Instrument** | PP3010T cryogenic preparation system | Quorum Technologies |
| **Instrument** | STELLARIS 5 confocal fluorescence microscope | Leica Microsystems |
| **Instrument** | Glacios cryo-transmission electron microscope (200 kV) | Thermo Fisher Scientific |
| **Instrument** | Falcon 4 direct electron detector | Thermo Fisher Scientific |
| **Instrument** | Titan Krios G4 cryo-transmission electron microscope (300 kV) | Thermo Fisher Scientific |
| **Instrument** | K3 direct electron detector | Gatan |
| **Instrument** | Absorbance plate reader (PhoA assay) | BIO-TEK Synergy HT Microtiter Plate reader |
| **Other** | Cu R2/2 200-mesh cryo-EM grids | Quantifoil; Quantifoil; Cat#Q2100CR2 (Electron Microscopy Sciences) |
| **Software** | MATLAB | MathWorks; https://www.mathworks.com/ |
| **Software** | Bio-Formats | (Linkert *et al.*, 2010); https://www.openmicroscopy.org/bio-formats/ |
| **Software** | PyCurv | (Salfer *et al.*, 2020); https://github.com/kalemaria/pycurv |
| **Software** | Python 3.13.18 | Python Software Foundation; https://www.python.org/ |
| **Software** | NumPy 2.5.3 | (Harris *et al.*, 2020); https://numpy.org/ |
| **Software** | SciPy 1.18.1 | (Virtanen *et al.*, 2020); https://scipy.org/ |
| **Software** | scikit-image 0.26.0 | (Van der Walt *et al.*, 2014); https://scikit-image.org/ |
| **Software** | Matplotlib 3.11.2 | (Hunter, 2007); https://matplotlib.org/ |
| **Software** | Pillow 12.3.0 | Clark and contributors; https://github.com/python-pillow/Pillow |
| **Software** | PyVista 0.49.2 | (Sullivan & Kaszynski, 2019); https://github.com/pyvista/pyvista |
| **Software** | VTK 9.7.2 | Kitware; https://www.vtk.org/ |
| **Software** | FFmpeg 6.1.1 | FFmpeg developers; https://ffmpeg.org/ |
| **Deposited data** | Cryo-electron tomograms | This paper; EMDB accession numbers pending |
| **Deposited data** | Raw tilt-series data | This paper; EMPIAR accession numbers pending |

## Resource availability

Requests for materials and further information should be directed to the lead contact.

## Materials availability

Plasmids generated in this study will be deposited in Addgene and made available upon publication.

## Data and code availability

Cryo-electron tomograms generated in this study will be deposited in the Electron Microscopy Data Bank (EMDB), and the corresponding raw tilt-series data will be deposited in the Electron Microscopy Public Image Archive (EMPIAR). Accession numbers will be provided upon publication.

All custom MATLAB scripts developed in this study for fluorescence image processing, quantitative fluorescence profiling, and three-dimensional membrane morphometry will be publicly available on GitHub at the time of publication. The repository will include documentation, analysis parameters, and representative input data to facilitate computational reproducibility and application of the analysis workflows to other biological systems. Custom Python scripts used for membrane segmentation, three-dimensional rendering and membrane-spacing analysis should also be included in the code release, together with the analysis-ready segmentations and source measurements where feasible.

Any additional information required to reanalyze the data reported in this paper is available from the lead contact upon request.

## Method details

### Experimental reproducibility and sampling

Cryo-ET experiments were repeated three to five times for each sample condition, with highly reproducible characteristic membrane architectures. Quantitative cryo-ET analyses were performed on reconstructed volumes containing multiple individual membrane structures; the number of structures sampled therefore exceeds the number of tomograms. For example, 1,886 heterologous vesicles were measured for outer diameter (Figure 1H), 1,241 isolated vesicles were analyzed for the curvature–diameter relationship (Figure S5D), and 1,154 vesicles contributed to the per-vesicle shape-index comparison (Figure 6F). These datasets may overlap. Tomogram-level summaries and hierarchical analyses were used as described below to account for clustering of membrane structures within tomograms; individual objects and surface elements were not counted as independent biological replicates.

### Plasmid construction

The *C. difficile* ferrosome proteins FezA (131 residues) and FezB (699 residues) were coexpressed from a pETDuet-1-based vector. FezA truncations were designed based on three regions defined by sequence analysis and structure prediction: TM1 (residues 1–26), α2 (27–73), and CTD (74–131). Plasmids encoding FezA, FezB, GFP and the indicated FezA variants are listed in the key resources table. DNA fragments were amplified using PrimeSTAR GXL Premix, treated with DpnI where plasmid templates were used, gel-purified (Monarch Spin DNA Gel Extraction Kit, New England Biolabs), and assembled using NEBuilder HiFi DNA Assembly (New England Biolabs). Assembly products were transformed into NEB 5-alpha competent *E. coli*, and all constructs used in subsequent experiments were verified by DNA sequencing. In most constructs used for Nile Red imaging, GFP was encoded in the second pETDuet-1 expression cassette and expressed independently of the target protein.

For lipid-targeted constructs, an NlpA-derived lipoprotein-targeting sequence was used in place of native TM1. In C–α2 and C–α2–CTD, FezA C30 provided the lipobox cysteine (LAG followed by CVKK…), retaining residues 30–73 and 30–131, respectively. In C–CTD, the lipobox LAGC was followed by FezA residues 74–131. For topology assays, C-terminal PhoA fusions were generated, and flanking residues K5/K7/K8 and S27/S28/D29 were substituted with Ala/Ala (3A3A), Ala/Lys (3A3K), or Asp/Lys (3D3K), respectively.

### Sequence analysis and structure prediction

FezA topology was predicted using TOPCONS 2.0,^37^ SignalP 6.0,^38^ and DeepTMHMM 1.0.^39^ A predicted AlphaFold model^33^ was used to guide the region boundaries. Nominal flank charge was calculated as the number of Lys and Arg residues minus the number of Asp and Glu residues within residues 1–9 and 24–33, excluding terminal charges. Mean hydrophobicity (H) and hydrophobic moment (μH) were calculated using the Eisenberg normalized consensus hydrophobicity scale^34^ with an 18-residue sliding window, a one-residue step and an α-helical rotation of 100° per residue. H was calculated as the arithmetic mean of residue hydrophobicities, and μH as the magnitude of their angular vector sum divided by window length. Helical wheels were generated for residues 9–26 (TM1), 47–64 (α2), and 82–99 (CTD).

### Bacterial culture and protein expression

Starter cultures were grown from frozen glycerol stocks in 25 mL LB containing the appropriate antibiotics at 37°C for 4–7 h with shaking at 250 rpm. A 20 mL aliquot was used to inoculate autoinduction medium (based on the method of Studier^57^) consisting of 900 mL LB, 50 mL 20× NPS (0.5 M (NH_4_)_2_SO_4_, 1 M KH_2_PO_4_ and 1 M Na_2_HPO_4_), 50 mL 20× 2052 (1.086 M glycerol, 55.5 mM glucose and 111 mM α-lactose), 1 mL 1 M MgSO_4_, and the appropriate antibiotics in a 2.5-L Thomson Ultra Yield flask. For Nile Red–DAPI fluorescence imaging, cultures were incubated at 37°C for 4 h and then at 20°C for 14 h with shaking at 250 rpm throughout. For cryo-EM, samples were collected after 7 or 14 h at 20°C, with shaking at 250 rpm throughout.

### Fluorescence microscopy

After autoinduction, bacterial cultures (1 mL) were pelleted at 5,000 × g for 5 min at room temperature and washed once with PBS (pH 7.4). Cells were resuspended in 500 μL Nile Red (5 μg/mL in PBS; prepared from a 1 mg/mL stock in DMSO) and incubated at 37°C for 15 min in the dark. Cells were collected by centrifugation, fixed in 500 μL 4% paraformaldehyde for 45 min at room temperature in the dark, washed twice with PBS, and resuspended in 50–200 μL PBS. For structured illumination microscopy (SIM), 5 μL of cell suspension was mounted under a 12-mm #1.5 coverslip, sealed with nail polish, and imaged immediately using a Nikon N-SIM system.

### Quantification of fluorescence profiles

Fluorescence intensity profiles were quantified using custom MATLAB scripts (.m files; MathWorks). The scripts, together with documentation and representative input data, will be made publicly available on GitHub at the time of publication.

SIM image stacks (.nd2 files) were imported into MATLAB using Bio-Formats.^58^ Nile Red and DAPI channels (561 and 405 nm acquisition labels, respectively; 488 nm for GFP when present) were identified from image metadata. Adjacent z-sections were registered using normalized cross-correlation of Nile Red and DAPI images, and the averaged translations were rounded to integer pixel values and applied to all channels. Mean-intensity z-projections were used for subsequent analysis. Cell-associated regions were identified from DAPI projections using Canny edge detection (thresholds of 0.10 and 0.25; σ = 5 pixels), followed by hole filling and two iterations of morphological thickening. Regions touching image borders or exceeding 3,000 pixels in area were excluded. The resulting masks were dilated by 3 pixels and filled. Images were aligned along the major axis of each region and sampled with a 5-pixel transverse margin beyond the typical nucleoid half-width. Feathered masks were applied to suppress signals from neighboring regions (dilation radius, 5 pixels; Gaussian width, 2 pixels). The median intensity of each isolated channel image was subtracted, negative values were set to zero, and fluorescence intensities were summed along the short axis to generate axial profiles.

Membrane and nucleoid boundaries were identified using an error-function step detector applied to peak-normalized Nile Red and DAPI profiles, respectively. The cell pole containing the larger fraction of total cellular Nile Red fluorescence between the membrane and nucleoid boundaries was designated the brighter pole. Regions with unsuccessful boundary detection or those otherwise rejected by the analysis pipeline were excluded. Background-corrected axial Nile Red profiles were aligned to the membrane boundary at each pole without length rescaling or interpolation. Profiles extended up to 50 pixels (0.032047 μm/pixel; approximately 1.60 μm) toward the cell interior and were truncated at the cell midpoint. The exterior extent was defined as the rounded-up 95th percentile of available pre-boundary profile lengths, with missing values represented as NaN. For each time point or construct, fluorescence intensities were normalized to the mean positive, non-NaN mid-cell Nile Red intensity pooled across three experimental replicates. Mean fluorescence profiles and pointwise 95% bootstrap confidence intervals (2,000 cell-level resamples, fixed normalization reference, and a minimum of five cells per position) were calculated separately for the brighter and dimmer poles. These intervals reflect cell-level variability rather than uncertainty between independent cultures.

For the illustrative single-cell panel, a representative cell was selected from accepted regions with major-axis lengths between 75% and 125% of the median and at least 10 valid profile positions. Among these candidates, the cell with a peak-to-midpoint Nile Red intensity ratio closest to 3 was selected. Channel images were scaled to their respective 1st and 99th intensity percentiles, and axial fluorescence profiles were normalized to their respective maxima and plotted against fractional axial position.

### Cryo-ET sample preparation

Following autoinduction (4 h at 37°C and 7 or 14 h at 20°C), 1 mL of bacterial culture was centrifuged at 5,000 × g for 5 min at room temperature. Cells were washed once with 1 mL PBS, pelleted under the same conditions, and resuspended in 0.2 mL PBS. Samples were vitrified using a Vitrobot Mark III (Thermo Fisher Scientific), following the procedure described previously^10^ with some modifications. Quantifoil Cu R2/2 200-mesh grids were glow-discharged for 50 s using an EMS 100 glow-discharge system. An initial 4 μL aliquot of cell suspension was deposited onto each grid and allowed to air-dry. A second 4 μL aliquot was applied immediately before plunge-freezing in liquid ethane. Vitrification was performed at 22°C and 100% relative humidity, with a single blotting step, and a blot offset of −1.5. Blotting times of 5 s were used for subsequent cryo-FIB milling. Vitrified grids were maintained under liquid nitrogen until further processing.

### Cryo-FIB lamella preparation

Cryo-FIB lamellae were prepared as previously described^10^ using a Helios G3 CX dual-beam focused ion beam–scanning electron microscope (Thermo Fisher Scientific) equipped with a Quorum PP3010T cryogenic preparation system. Vitrified grids were mounted onto a 45° pre-tilted shuttle under liquid nitrogen and transferred under vacuum to the cryogenic preparation chamber maintained at −175°C. The grids were sputter-coated with platinum at 10 mA for 20 s, followed by deposition of a protective organometallic platinum layer using the gas injection system for approximately 8 s at a working distance of 6 mm. The deposited layer was exposed to the ion beam at 1 nA for 30 s. Lamellae were progressively thinned using decreasing ion beam currents from 0.2 nA to 0.2 pA, with the stage tilt reduced from 23° during initial milling to 18° during final polishing. Expansion joints were introduced during rough milling, and lamella widths were progressively reduced to improve mechanical stability. Final lamellae were approximately 200 nm thick and were stored under liquid nitrogen until imaging.

### Cryo-correlative light and electron microscopy (cryo-CLEM)

For cryo-CLEM, vitrified *E. coli* cells coexpressing FezA and GFP–FezB were first subjected to cryo-FIB milling as described above. Grids containing the resulting lamellae were transferred to a Leica STELLARIS 5 confocal fluorescence microscope (Leica Microsystems) for imaging under cryogenic conditions. GFP fluorescence was recorded to identify the spatial distribution of GFP–FezB, while autofluorescence in the red channel was used to delineate the lamella boundaries. The grids were subsequently transferred to a Glacios cryo-transmission electron microscope (Thermo Fisher Scientific). Cryogenic fluorescence images were registered to low-magnification electron micrographs by matching the lamella contours visible in the red autofluorescence and electron microscopy images. The corresponding GFP fluorescence distribution was mapped onto the electron micrographs to guide the selection of GFP-positive and GFP-negative regions for tilt-series acquisition and subsequent three-dimensional reconstruction.

### Cryo-ET image acquisition and reconstruction

Cryo-ET data were acquired using either a 200-kV Glacios equipped with a Falcon 4 direct electron detector or a 300-kV Titan Krios G4 equipped with a Gatan K3 direct electron detector. Tilt series were collected automatically using Tomography 5 software (Thermo Fisher Scientific), as previously described.^10^ Data collected on the Glacios were acquired at pixel sizes of 2.47 Å or 1.94 Å. Data collected on the Titan Krios were acquired at a pixel size of 2.62 Å. For cryo-FIB-milled specimens, an initial stage tilt of ±11° was applied to compensate for the inclination of the lamella relative to the grid plane, and tilt series were acquired over a range of ±48° relative to this starting angle with an interval of 2°. The nominal defocus ranged from −5 to −8 μm, with a cumulative electron dose of approximately 120 e⁻/Å^2^. Tilt-series alignment and tomogram reconstruction were performed using IMOD^59^ or AreTomo.^60^

### Vesicle outer-diameter measurement

The outer diameters of intracellular vesicles (Figure 1H) were measured using custom Python scripts. For *E. coli* coexpressing FezA and FezB, vesicles were identified in four NAD-filtered tomograms (9.88 Å voxel size) using template matching with circular membrane profiles, followed by automated detection and segmentation. Vesicle boundaries were determined from membrane density profiles, and the outer diameter was calculated as the diameter of a circle with an equivalent enclosed area. Only vesicles with clearly defined membrane boundaries, appropriate size (16–45 nm membrane-centerline diameter), and intracellular localization were included, yielding 1,886 vesicles. The automated measurements were validated against 282 manually curated vesicles, with 252 correctly identified and a median diameter difference of less than 0.1 nm (SD, 0.5 nm).

For *C. difficile*, vesicles were identified in seven tomograms using a similar template-matching and segmentation approach. Only vesicles with continuous membrane boundaries, clearly distinguishable lumens, and consistent profiles across adjacent slices were included. This analysis identified 30 vesicles in four tomograms (10.48–12.44 Å voxel size), of which 29 were included in Figure 1H following expert review.

Both measurement procedures were validated using simulated vesicles of known diameters, with measurement deviations of approximately 0.4–0.6 nm. Only in-plane diameters were measured to minimize errors associated with the missing wedge in cryo-electron tomography. Data are presented as mean ± SD of individual vesicles.

### Membrane segmentation and three-dimensional visualization

Tomograms of the FezAB, FezA, TM1–α2, TM1–CTD and C–α2–CTD samples were filtered by nonlinear anisotropic diffusion (NAD; nad_eed_3d, IMOD), with voxel sizes of 9.88 Å (FezAB, FezA, TM1–α2 and TM1–CTD) and 15.2 Å (C–α2–CTD). The GFP-only and FezB tomograms were segmented from unfiltered AreTomo reconstructions (15.2 and 15.52 Å voxel size, respectively); for these two datasets, slices were smoothed with a one-voxel Gaussian for display only. One C–α2 volume was processed using IsoNet^61^ (7.6 Å voxel size); this scale was determined by registration to the NAD-filtered reconstruction of the same tilt series (relative y-axis rotation, 18°). Sheet-like densities were enhanced by Hessian filtering (σ = 2 and 3 voxels), and ridges were detected using hysteresis with a twofold-binned volume to suppress fine cytoplasmic texture.

Outer and inner membranes were traced slice by slice in polar coordinates using dynamic programming. Density support was evaluated against null traces in membrane-free regions (95th and 99.5th percentile hysteresis thresholds); weak stretches were assessed using membrane-aligned averages. Gaps of up to 45 nm or six slices were bridged, with larger gaps left unlabeled. Vesicle candidates were detected by ring-template cross-correlation on every second slice, linked across slices, and reviewed individually; template radii were 8–40 voxels (TM1–α2, 8–34; C–α2–CTD, 5–13), spanning the observed vesicle sizes at the voxel size of each dataset. Outlines followed the local density minimum within one pixel of the preceding outline, with density support above the 99th percentile of cytoplasmic null traces and ≥70% ring visibility. Unresolved surfaces were left open. Tubules were tracked using watershed propagation of the membrane-filter response, accepting profiles with ≥86% ridge support or ≥75% with corroborating geometric or lumen evidence; oblique open profiles were traced along regularized centerlines. Inner-membrane invaginations were traced using least-cost paths constrained to within 5–7 voxels of the adjacent slice. Per-slice flood-fill tests assessed local separation of periplasm and cytoplasm, not three-dimensional closure or scission.

In the GFP-only and FezB datasets, where no conspicuous internal membrane accumulations were segmented, only the cell envelopes were segmented, and each cell was traced separately so that adjacent outer membranes of neighboring cells were not merged. Membrane labels were represented as sheets with thickness equal to the full width at half maximum of the averaged membrane density profile, except in the TM1–CTD and envelope-only datasets, where a fixed band of 4.6–5.9 nm was used. Display meshes were generated by marching cubes (0.5 isovalue of antialiased label coverage), Taubin smoothing (30 iterations), and decimation; vertices were checked to remain within three voxels of a labeled voxel. Three-dimensional renderings and movies were generated in PyVista/VTK using an orthographic camera and a fixed grayscale display window. The segmentation and visualization scripts were developed with the assistance of Claude (Anthropic). The resulting display meshes, three-dimensional renderings, and movies were used for visualization purposes only and were not used for quantitative membrane morphometry. Movies show reconstructed slices and their corresponding accumulated static segmentations, followed by rotation of the model about the y axis. Candidate intraperiplasmic profiles were assessed qualitatively by their position between traced outer and inner membranes; no systematic incidence or closure analysis was performed.

Segmentation reproducibility was assessed by translating labels by ±4–8 voxels in x and y and comparing membrane-filter responses, checking movie frames against the corresponding reconstructed slices, and rerunning the pipelines to compare label volumes voxel by voxel. Directly density-supported labels showed maximal responses at zero displacement (1.3–1.8-fold relative to displaced positions). Repeat runs reproduced the FezAB and C–α2 label volumes exactly. These checks assess density alignment and computational reproducibility, rather than independent segmentation accuracy. Reported software versions were Python 3.13.18, NumPy 2.5.3, SciPy 1.18.1, scikit-image 0.26.0, Matplotlib 3.11.2, Pillow 12.3.0, PyVista 0.49.2, VTK 9.7.2 and FFmpeg 6.1.1.

### Membrane curvature and shape analysis

Internal membrane geometry was quantitatively assessed using statistical surface meshes generated independently of the visualization workflow described above and analyzed with PyCurv^46^ (Figure S5A). Surfaces were generated from skeletonized membrane segmentations with the Surface Morphometrics pipeline^47^ (extrapolation distance, 2 nm; octree depth, 10; point weight, 4; 10 neighbors; one smoothing iteration; isotropic remeshing to a target triangle area of 2 nm^2^; no simplification), and curvatures were estimated with PyCurv (minimum component size, 30 triangles). Meshes were derived from NAD-filtered tomograms (voxel size, 9.88–15.2 Å), except those of the three C–α2 tomograms and of three TM1–α2 tomograms (two of which were included in characteristic-structure analyses), which were derived from IsoNet-corrected tomograms (voxel size, 7.6–7.75 Å). Local curvedness was quantified from the two principal curvatures (κ_1_ and κ_2_) with units of nm^-1^. We analyzed all internal membrane surfaces and, separately, the characteristic structures associated with each construct: small vesicles (FezAB, FezA and TM1–α2), whorl layers (TM1–CTD and C–α2–CTD), or tubules (C–α2). Other internal membranes and fragments were distinguished from the characteristic class, and their area contributions were recorded for each tomogram (Figure S5A,B). Classes were assigned from the segmentation geometry, without using curvature. Connected components of each surface mesh that extended ≤ 80 nm in x and y were classed as isolated vesicles if their area was at least 0.3πd^2^ (d, the larger of the two extents) and as fragments otherwise. For all other membrane, enclosed lumens were identified in every xy, xz and yz section of the binary segmentation as background regions that did not touch the section border. A mesh element was classed as a small closed profile (a vesicle wall or tubule cross-section) if, in any of the three orientations, it lay within 5 nm (rounded up to whole voxels) of an enclosed lumen with an equivalent diameter of 8–60 nm and a round outline (axis ratio of its moment ellipse ≥ 0.35 and area ≥ 0.6 of the ellipse area); the round-outline criterion excludes the thin gaps between whorl layers. Other elements of the same component within 15 nm of a small closed profile (six propagation steps of 2.5 nm) were added as caps unless they bounded only lumens ≥ 60 nm. Isolated vesicles, small closed profiles and caps formed the small class, and the remaining membrane, other than fragments, formed the large class (large compartments, multilamellar bodies and whorl layers). The characteristic structure was the small class for FezAB, FezA and TM1–α2 (vesicles) and for C–α2 (tubules), and the large class for TM1–CTD and C–α2–CTD (whorl layers). Tomograms with less than 0.02 μm^2^ of characteristic membrane were not included in characteristic-structure analyses (one IsoNet-derived TM1–α2 tomogram). Comparisons of all-internal-membrane and characteristic-structure measurements were made within the same tomograms (Figure S5C). For isolated vesicles, measured curvedness was compared with the spherical reference 2/diameter_xy (Figure S5D,E). Sensitivity to lumen-size and object-size thresholds and cap propagation was evaluated by expressing median curvedness relative to the default analysis (Figure S5F). Curvedness is defined as C = √[(κ_1_^2^ + κ_2_^2^)/2], independent of the choice of normal orientation.

For the principal-curvature analysis, curvatures were taken from the same PyCurv augmented vector voting estimates (radius_hit = 8 nm), with mesh elements within 3 nm of a surface border excluded. The principal curvature of larger absolute value was represented as positive (κ_1_), and the second principal curvature (κ_2_) was signed relative to it, so that κ_2_/κ_1_ equals 1 for an ideal sphere, 0 for an ideal cylinder and −1 for a symmetric saddle (Figure 6A). Shape analyses were restricted to curved membrane (curvedness ≥ 0.02 nm^-1^) so that shape estimates were not dominated by near-planar surfaces. This lower limit applied to tomogram-level |S| medians, |S| distributions and shape-class fractions. Medians of κ_1_, κ_2_ and κ_2_/κ_1_ used elements with curvedness of 0.02–0.2 nm^-1^, the joint distributions in Figure 6A used all elements with curvedness ≤ 0.2 nm^-1^ (no lower limit), and per-vesicle |S| used all elements of each vesicle. The absolute shape index^32^ was defined as |S| = |(2/π) arctan[(κ_1_ + κ_2_)/(κ_1_ – κ_2_)]|, with limiting values of 1 for an ideal sphere, 0.5 for an ideal cylinder, and 0 for a symmetric saddle; it is undefined for an exactly planar surface. |S| describes the local shape of the surface at each mesh element and is not a measure of whole-object sphericity. Joint distributions of κ_1_ and κ_2_ were accumulated with membrane-area weighting, normalized within each tomogram and averaged across tomograms with equal weight (Figure 6A); annotated κ_2_/κ_1_ values are means of the tomogram-level, area-weighted medians of the local ratio. Area-weighted |S| distributions and tomogram-level area-weighted medians of |S|, κ_1_ and κ_2_ were compared across characteristic structures (Figures 6C–6E and S9A). Low-curvature whorl layers were displayed separately in the curvedness–shape-index summary (Figure 7A). The κ_2_/κ_1_ values in Figure 7C are reported as mean ± SD of tomogram-level area-weighted medians; the schematic patches illustrate local geometry rather than molecular orientation. For vesicular objects, the mid-membrane diameter in the xy plane, its interquartile range within each tomogram and the per-object median |S| were compared (Figure 6F). The fraction of characteristic membrane area contained in discrete vesicles was calculated as the summed area of separate small-vesicle objects divided by the characteristic-structure area of the same tomogram (Figure S9B). Local shape classes were defined as sphere-like (|S| ≥ 0.75), cylinder-like (0.375 ≤ |S| < 0.75) and saddle-like (|S| < 0.375), and their areas were expressed as fractions of the analyzed characteristic-structure area (Figures S9C and S9D). Elements with curvedness ≥ 0.02 nm^-1^ made up 96%–100% (FezAB), 87%–95% (FezA), 77%–95% (TM1–α2), 79%–89% (C–α2), 11%–26% (TM1–CTD) and 6%–12% (C–α2–CTD) of the characteristic-structure area per tomogram. For whorl layers, |S| distributions and shape-class fractions therefore describe only the curved minority of the layer area, and 74%–94% of the area in the Figure 6A maps has curvedness < 0.02 nm^-1^ and lies near the origin. Missing-wedge-induced anisotropy can elongate reconstructed vesicles and bias principal-curvature and shape-index estimates; the magnitude and direction of the bias may depend on orientation, reconstruction and segmentation.

### Measurement of membrane spacing

Center-to-center distances between adjacent whorl layers and between the outer and inner membranes were measured along the local membrane normal in three dimensions using custom Python scripts. NAD-filtered tomograms (nad_eed_3d, IMOD; TM1–CTD, 9.88 Å voxel size, binned twofold for analysis; C–α2–CTD, 15.2 Å) were used. Whorl regions were outlined on tomographic slices, excluding the envelope and whorl cores containing other compartments or cytoplasm; for one tomogram, a three-dimensional segmentation defined the region.

After Gaussian smoothing (σ = 1.5 nm), membrane normals were estimated from the density structure tensor (gradient scale, 2.5 nm; integration scale, 8 nm); normals inclined >50° to the slice plane were excluded. Density profiles were sampled at 0.4-nm intervals from a 6-nm seed grid and averaged over a 3 × 3 patch (3-nm spacing). Membrane centers were identified as density minima using a tomogram-specific prominence threshold derived from the bimodal prominence distribution. Neighboring membranes 8–70 nm apart were paired if no weaker minimum lay between them and their normals agreed within 20°. Distances perpendicular to the pair midplane were pooled in 6-nm cells and retained if ≥12 neighboring cells within 15 nm reported the same gap.

For envelope spacing, the outer membrane was traced across slices by searching averaged density profiles (24 voxels along the membrane) within ±3 voxels of the previous position. The same pairing parameters and prominence threshold were applied, retaining pairs beginning within 6 nm of the outer membrane and ending at the first membrane >18 nm inward, thereby excluding a thinner presumptive peptidoglycan density. Whorl pairs involving the envelope or outside the cell were excluded. Validation on synthetic stacks and envelopes with noise and a missing wedge recovered spacing within 0.1 nm; whorl spacing agreed within 2% of the autocorrelation-derived density period. Analyses used Python 3.13, NumPy 2.5, SciPy 1.18, scikit-image 0.26 and Matplotlib 3.11. The scripts and region annotations were developed with assistance from Claude (Anthropic).

### Alkaline phosphatase (PhoA) activity assay

Bacteria harboring the indicated reporter plasmids were grown in 5 mL LB with the appropriate antibiotics at 37°C to OD_600_ ∼1.0. A 1 mL aliquot was transferred to 4 mL fresh LB and grown to OD_600_ 0.4–0.8. Cultures were shifted to 20°C for 15 min and induced with 0.04 mM IPTG for 5 h at 20°C. Separate 1 mL aliquots were used for reporter activity and OD_600_ measurements.

For PhoA assays, 1 mL of induced culture was pelleted (6,000 rpm, 3 min), washed with ice-cold buffer (10 mM Tris-HCl, 10 mM MgSO_4_, pH 8.0), and resuspended in 1 mL PM1 buffer (1 M Tris-HCl, 0.1 mM ZnCl_2_, 1 mM iodoacetamide, pH 8.0). Cells were permeabilized with 20 μL chloroform and 20 μL 0.05% SDS, vortexed for 10 s, incubated at 37°C for 5 min, and cooled on ice for 5 min. Following phase separation, 100 μL of aqueous phase was transferred to a 96-well plate and mixed with 50 μL p-nitrophenyl phosphate (pNPP; 0.15% in PM1). Reactions were incubated at room temperature until yellow color developed. Absorbance at 415 nm was recorded, and reactions were stopped with 50 μL 2 M NaOH. Activity was expressed as A_415_ normalized to OD_600_.

### Quantification and statistical analysis

For curvedness, area-weighted means were calculated at the tomogram level for both all internal membranes and characteristic membrane structures; group summaries are displayed with individual tomogram measurements. These tomogram-level means excluded mesh elements with curvedness > 0.2 nm^-1^ (equivalent to a spherical radius below 5 nm). Such elements are local mesh irregularities (values of up to 176 nm ¹) that otherwise dominate the mean; they made up 0.03%–2.3% of the membrane area per tomogram, except in the IsoNet-derived TM1–α2 meshes (3.0%–4.7% of all internal membranes and 7.3%–9.8% of the vesicle class). Without this exclusion, the comparison of FezAB with FezA gave *p* = 0.071 for all internal membranes and for vesicles (Figures 2G and 2H); with tomogram-level medians and no exclusion, it gave *p* = 0.036 for both. The pairwise results in Figures 3H and 5D did not change in significance under any of the three definitions. The same exclusion applies to the mean curvedness in Figure 7A. Violin widths and line distributions depict membrane surface-area fractions per curvedness bin rather than kernel-density estimates of tomogram means. The paired analysis in Figure S5C uses tomogram-level medians, distinct from the means in the main figures. Repeated reference groups across figures represent overlapping datasets and are not independent comparisons. For tomogram-level shape analyses, the tomogram was the analytical unit (n = 5, 3, 5, 3, 3 and 5 tomograms for FezAB, FezA, TM1–α2, C–α2, TM1–CTD and C–α2–CTD, respectively); local mesh elements and multiple objects within one tomogram were not independent biological replicates. Four-group comparisons of κ_1_ and κ_2_ used one-way ANOVA on tomogram-level medians followed by Tukey–Kramer post hoc tests, and shape-index comparisons used untransformed values. The grouped comparison of the three vesicle-forming constructs with C–α2 was evaluated as a contrast (weights 1/3, 1/3, 1/3, −1) within the same ANOVA using the pooled error term, and is the source of the values *p* = 0.002 for |S| and *p* = 0.001 for κ_2_; these *p* values are from the ANOVA contrast rather than a rank test. Two-group comparisons of tomogram-level values used two-sided exact Mann–Whitney U tests. Three- and four-group comparisons of curvedness (Figures 3H and 5D) used one-way ANOVA on log-transformed tomogram means followed by Tukey–Kramer post hoc tests. Per-vesicle |S| was compared using a linear mixed model with construct as a fixed effect and tomogram as a random intercept (n = 1,154 vesicles). Figures S5E and 6F show the same isolated vesicles; in both, FezAB and FezA were compared using tomogram-level medians (two-sided exact Mann–Whitney U test, *p* = 0.036), and the values above the violins in Figure S5E are pooled medians. In figures, comparisons reaching p < 0.05 are labeled with the p value and the rest are labeled n.s.; n.s. indicates that a comparison did not reach this threshold, not that the groups are equivalent. Unless stated otherwise, error bars denote mean ± SD of tomogram-level values, and *p* values are unadjusted except where Tukey–Kramer is stated.

For membrane spacing, one whorl-containing cell per tomogram was analyzed (TM1–CTD, n = 3; C–α2–CTD, n = 5). Local measurements represented approximately 36 nm^2^ of surface midway between membranes (983–113,814 whorl and 1,242–8,506 envelope measurements per tomogram). The median was calculated per tomogram, and group data are presented as mean ± SD of tomogram medians. Violin plots display local measurements (1st–99th percentiles), with equal tomogram weighting for combined distributions. Between-construct comparisons used two-sided exact Mann–Whitney U tests; within-tomogram comparisons of whorl and envelope spacing used two-sided paired t tests. Ratios of median whorl to envelope spacing were compared by two-sided exact Mann–Whitney U tests. Spacing *p* values were not adjusted for multiple comparisons.

