## Supplemental Information for "Combinatorial control of membrane architecture by a bacterial ferrosome protein"

This document contains supplementary figures (Figures S1–S10) and their legends, along with legends for supplementary videos (Videos S1–S8), providing additional experimental evidence, quantitative analyses, methodological validation, and three-dimensional visualization of membrane architectures supporting the findings presented in the main manuscript. Supplementary videos were generated independently of the quantitative membrane morphometry workflow.

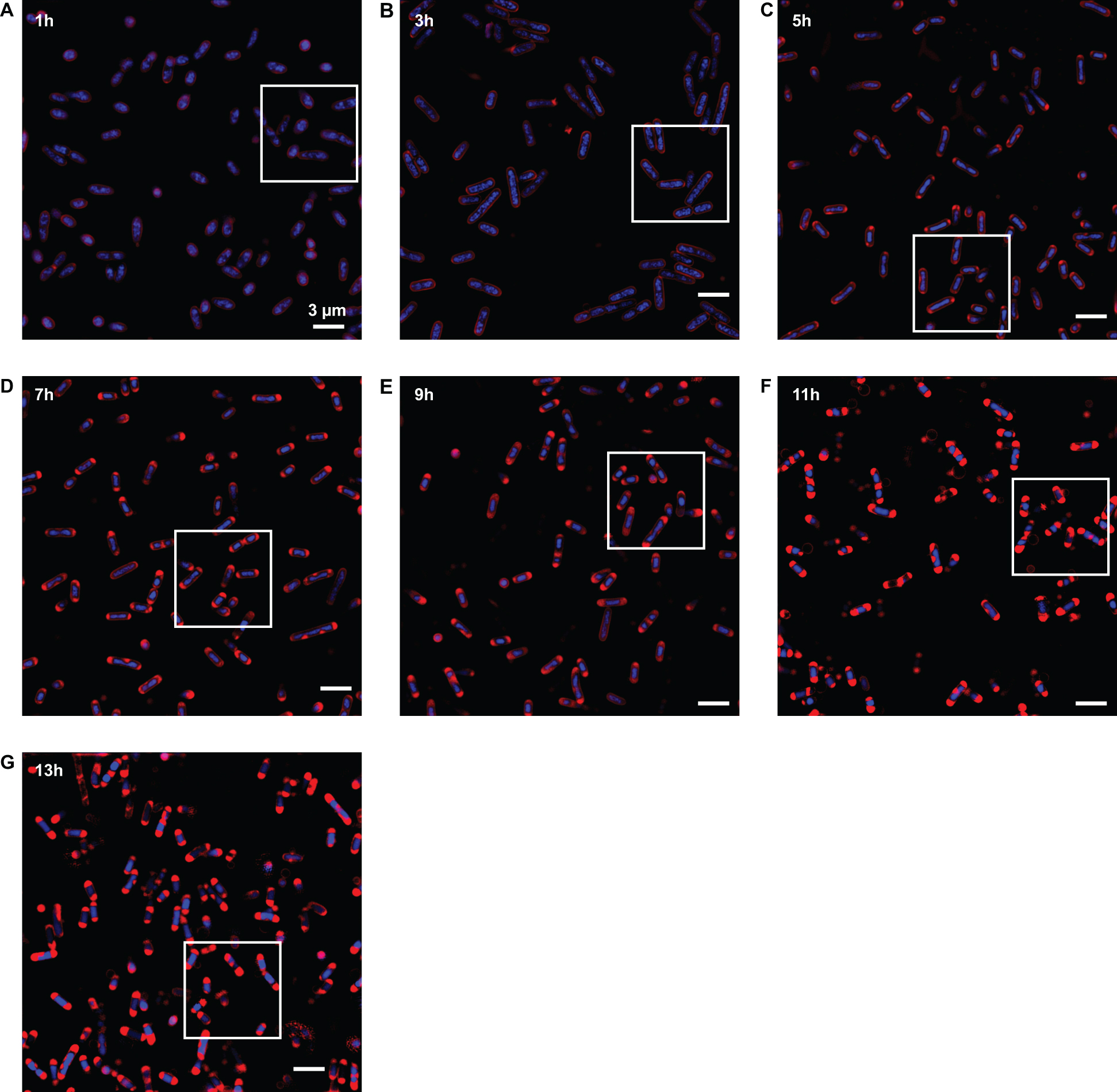

### Figure S1. Additional Nile Red/DAPI fluorescence fields for FezAB coexpression at 1, 3, 5, 7, 9, 11 and 13 h (A–G).

Boxes indicate regions selected for illustration in the main figure; scale bars: 3 μm.

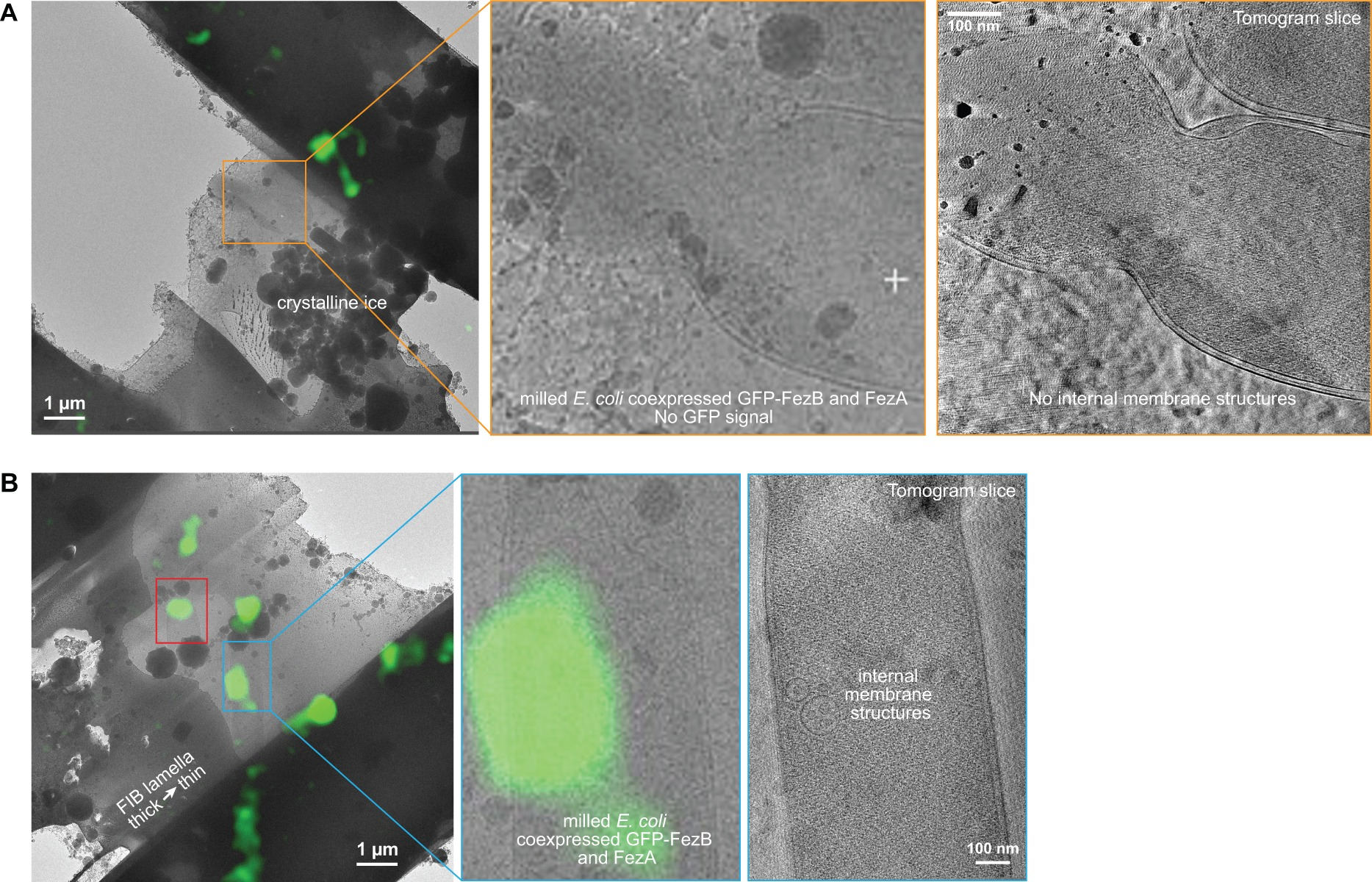

**Figure S2. Additional cryo-CLEM examples for cells coexpressing GFP–FezB and FezA.**

(A) Examined GFP-negative region without conspicuous internal membrane structures in the correlated tomographic field. (B) GFP-positive region with internal membrane structures. These are representative correlations, not a population-level association analysis. Scale bars: 1 μm (A and B, montages) and 100 nm (A and B, tomographic slices).

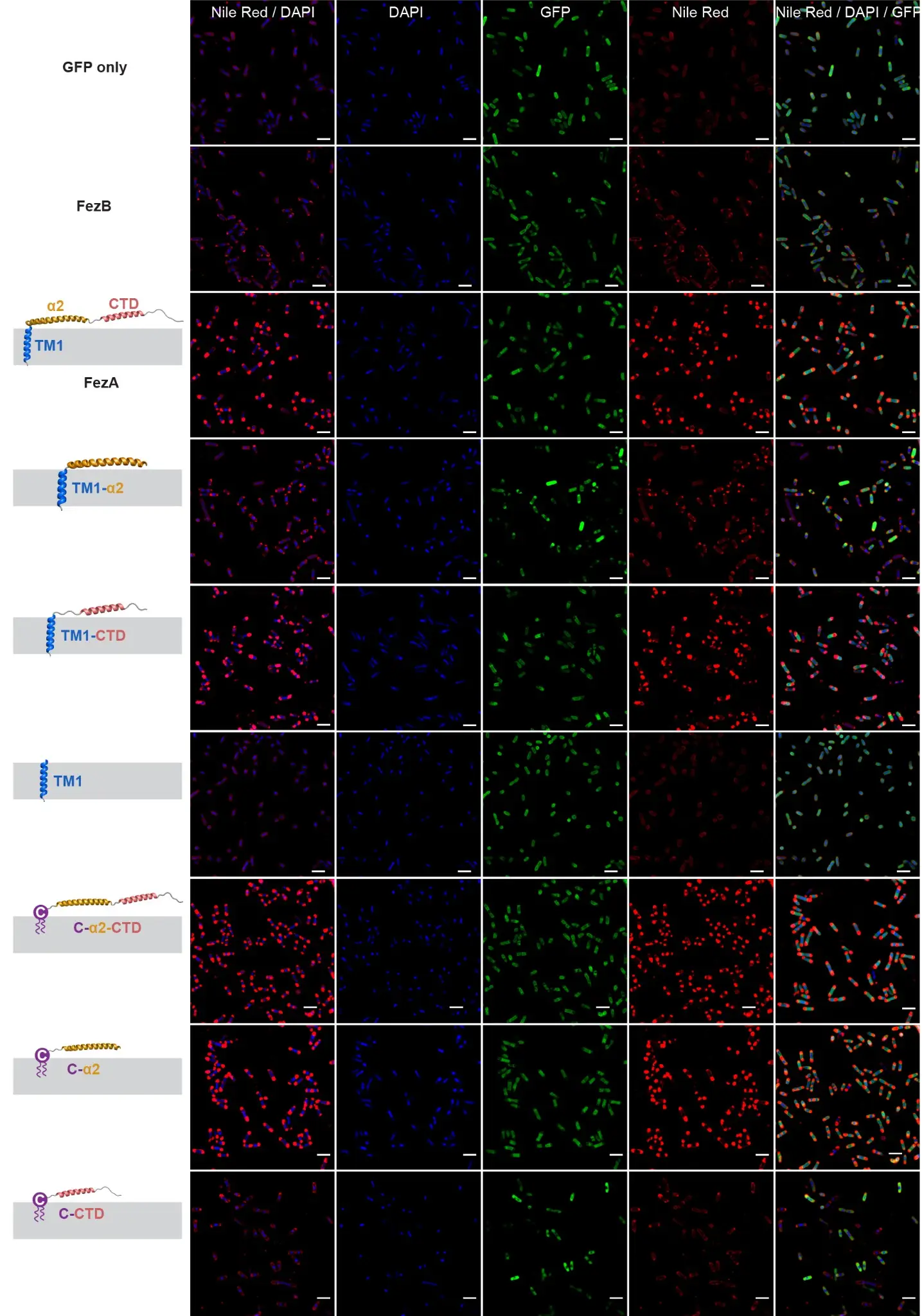

**Figure S3. GFP fluorescence accompanying Nile Red imaging experiments, related to Figures 2, 3 and 5.**

Representative fluorescence fields for GFP only, FezB, FezA, TM1–α2, TM1–CTD, TM1, C–α2–CTD, C–α2 and C–CTD. Columns show the Nile Red/DAPI merge, DAPI, GFP, Nile Red, and the Nile Red/DAPI/GFP merge. Construct schematics are shown at left where applicable. In most constructs, GFP is expressed independently from the second expression cassette of the pETDuet-1 vector. The GFP channel therefore provides indirect support for expression from the vector, but it is not a direct measure of the abundance, stability, or subcellular localization of the target protein. Scale bars, 3 μm.

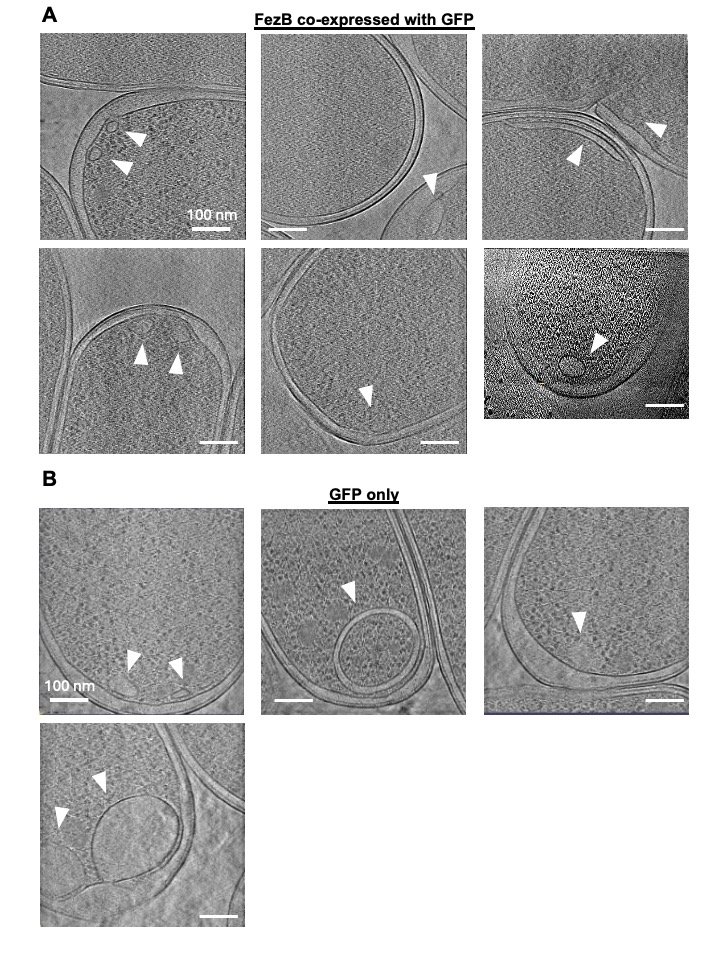

**Figure S4. Occasional membrane-remodeling structures in FezB- and GFP-expressing *E. coli* cells, related to Figure 2.**

(A and B) Representative cryo-ET slices of *E. coli* cells coexpressing FezB and GFP (A) or expressing GFP alone (B). White arrowheads indicate local membrane-remodeling features, including inner-membrane invaginations and vesicle-like structures. These features were observed in both expression conditions, without the extensive accumulation of internal membranes characteristic of FezA-expressing cells. Scale bars, 100 nm.

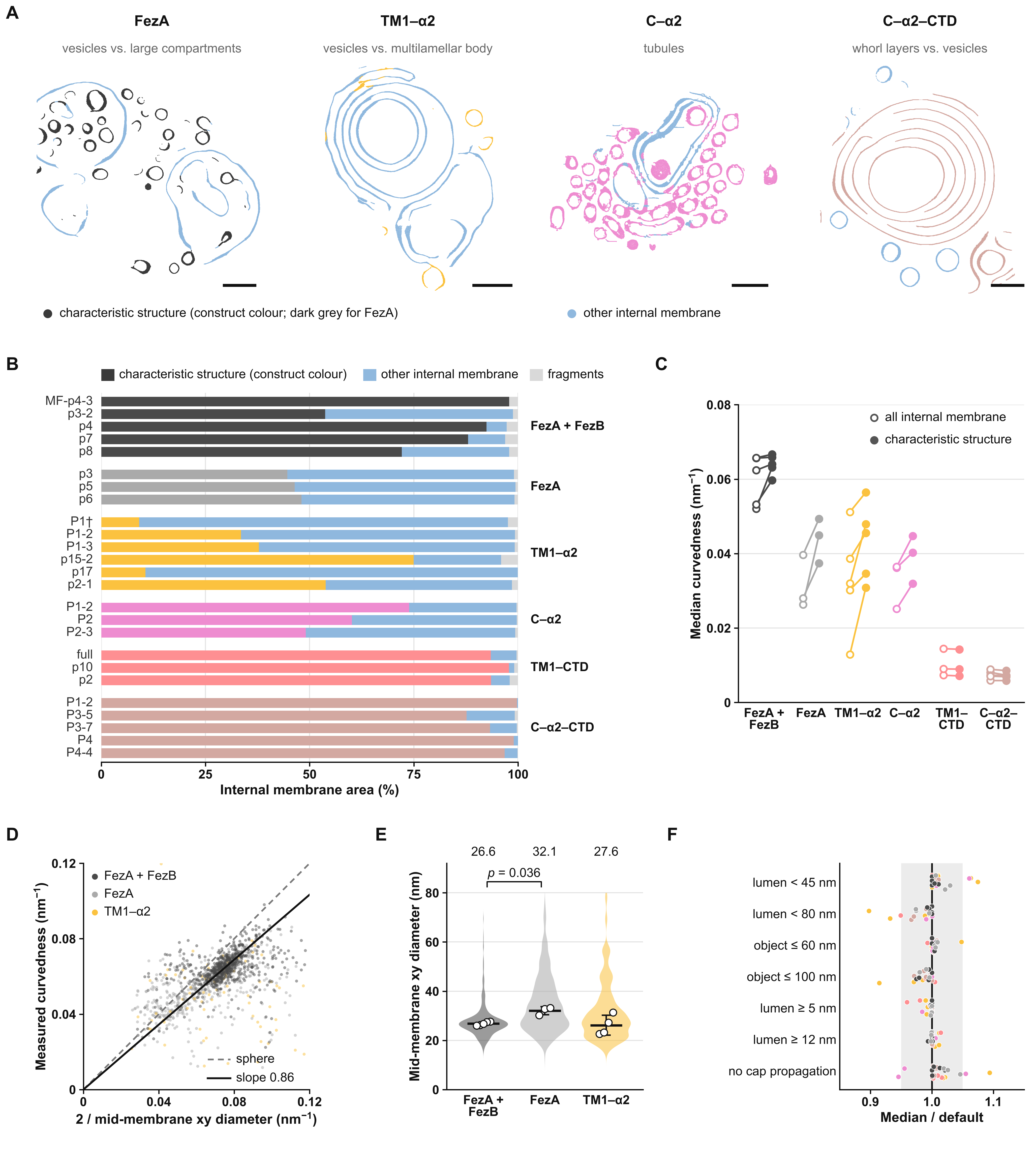

**Figure S5. Morphology-resolved membrane classification and validation of curvedness measurements, related to Figures 2, 3, 5 and S6.**

(A) Mid-tomogram slabs (±6 nm) of the PyCurv statistical meshes illustrating characteristic structures (construct colors; dark gray for FezA) and other internal membranes. Scale bars, 100 nm. (B) Fraction of internal membrane area assigned to characteristic structures, other membranes and fragments for each labeled tomogram. (C) Paired tomogram-level median curvedness for all internal membranes (open circles) and characteristic structures (filled circles). (D) Relationship between measured curvedness and 2/diameter_xy for isolated vesicles (n = 1,241 objects). Dashed line, ideal sphere reference; solid line, median ratio of measured curvedness to the spherical reference (slope, 0.86). (E) Distribution of isolated-vesicle xy diameters for FezA + FezB, FezA and TM1–α2; annotated values are 26.6, 32.1 and 27.6 nm, respectively. *p* = 0.036 for the indicated comparison (two-sided exact Mann–Whitney U test on tomogram medians). (F) Sensitivity of median curvedness to the indicated lumen-size, object-size and cap-propagation criteria, expressed relative to the default analysis. Colors identify constructs as in Figure S6.

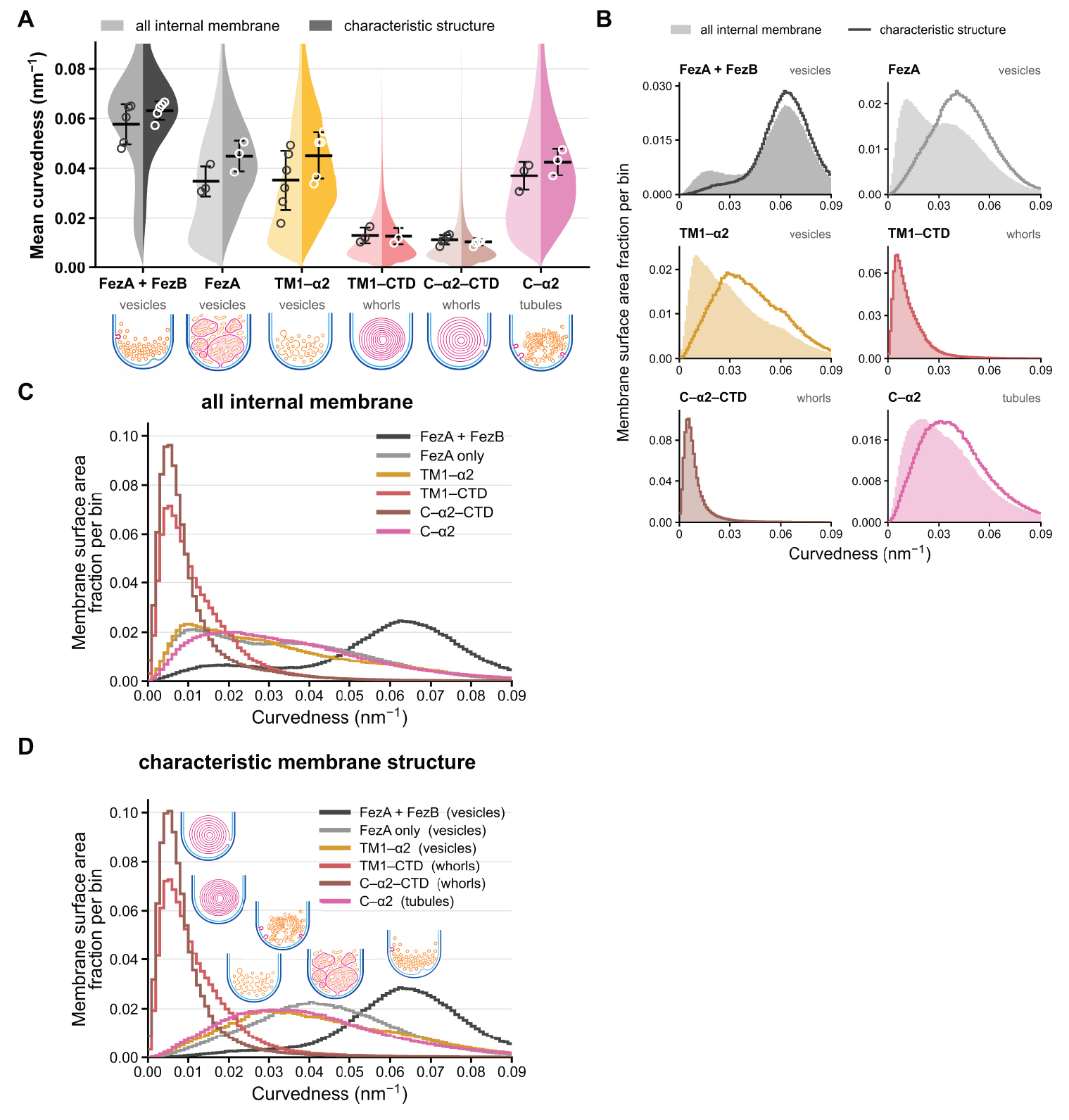

**Figure S6. Cross-construct comparison of all-internal-membrane and characteristic-structure curvedness, related to Figures 2, 3 and 5.**

(A) Split violin plots comparing all internal membranes (lighter half) with characteristic membrane structures (darker half) for the six constructs. Dots indicate tomogram-level mean curvedness; bars show group summaries. Schematics illustrate the predominant architectures. (B) Construct-specific surface-area distributions for all internal membranes (filled) and characteristic structures (lines). (C and D) Overlay of surface-area fraction distributions for all internal membranes (C) and characteristic vesicles, whorl layers or tubules (D). Characteristic structures are vesicles for FezAB, FezA and TM1–α2; whorl layers for TM1–CTD and C–α2–CTD; and tubules for C–α2. Curvedness is expressed in nm^-1^. Schematics are not to scale.

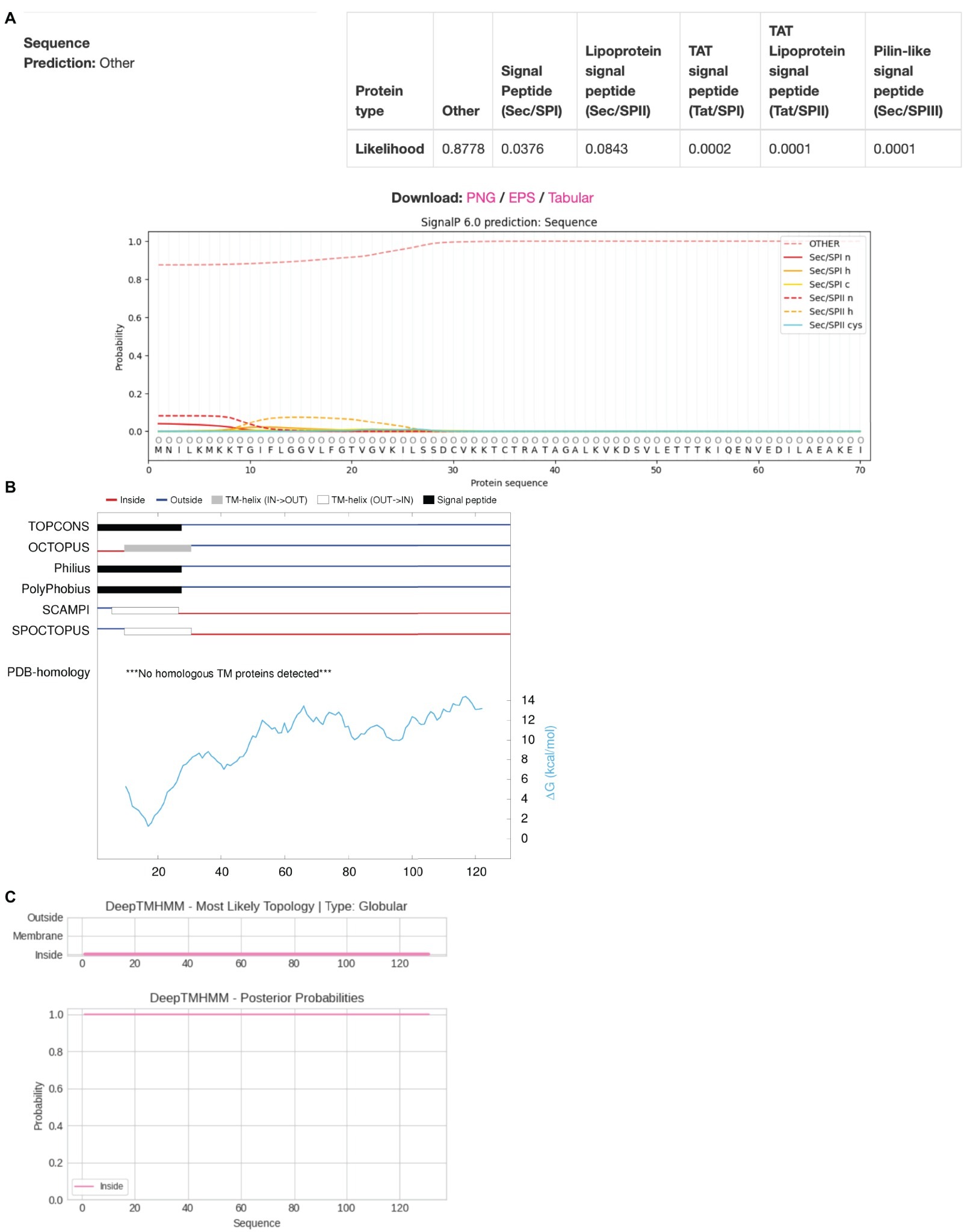

**Figure S7. Divergent sequence-based predictions for FezA.**

(A) SignalP 6.0 (OTHER class; residue-level plot displays residues 1–70). (B) TOPCONS and constituent predictors. (C) DeepTMHMM (GLOB; zero predicted transmembrane regions). Original server outputs illustrate the lack of a consensus assignment of membrane insertion or sidedness.

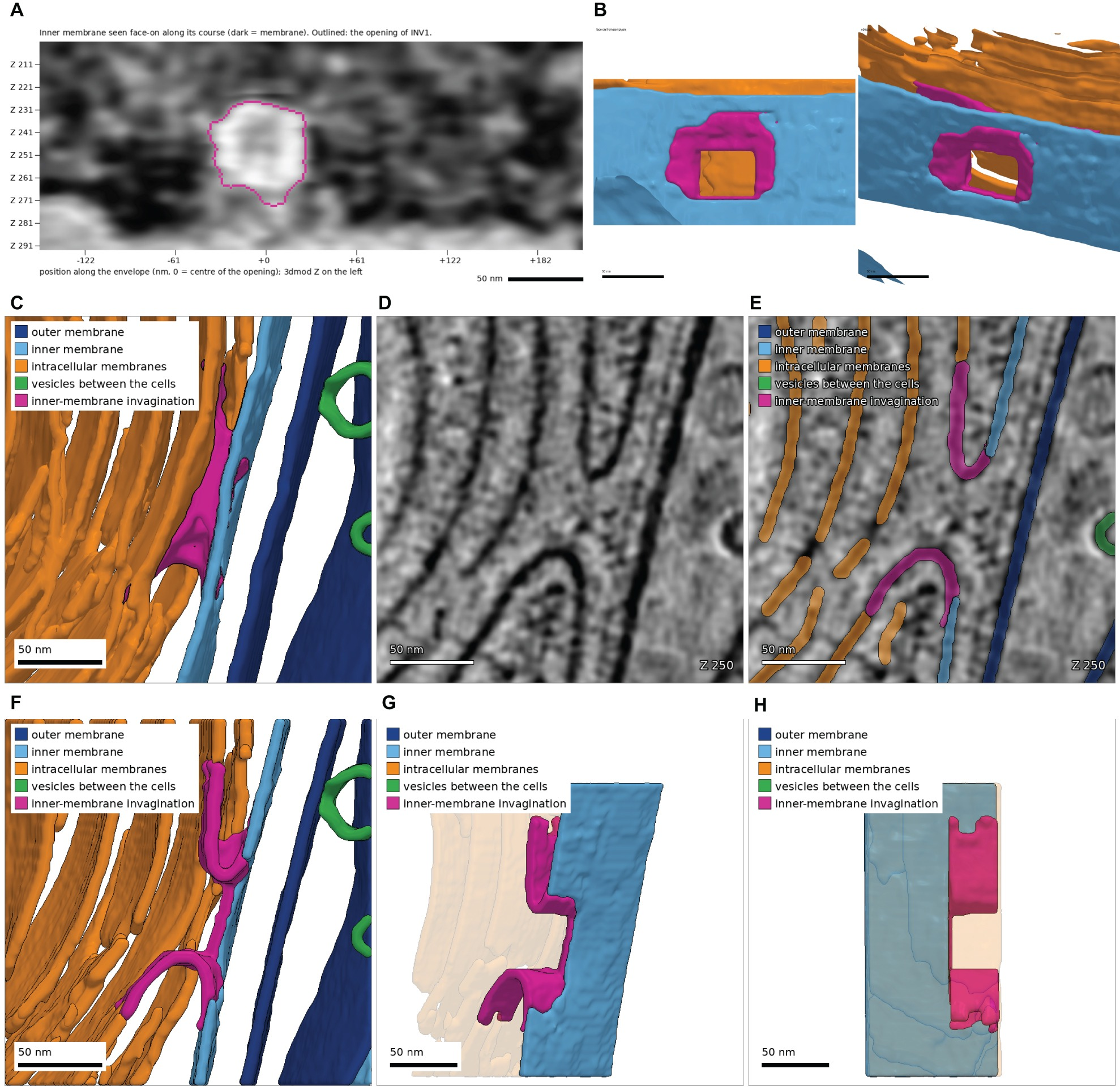

**Figure S8. Inner-membrane remodeling at a multilamellar whorl in C–α2–CTD-expressing cells.**

(A) Face-on view of the traced IM region with outlined opening. (B) Corresponding 3D views. (C–F) Representative segmentation, tomogram slice and overlay of IM-connected membrane profiles, including inward membrane remodeling. (G,H) Additional views of the remodeling site with selected membranes rendered transparent or omitted for visualization. Dark blue, OM; light blue, IM; orange, intracellular membranes; green, vesicles between cells; magenta, inner-membrane remodeling. The segmented views are static and do not demonstrate scission or complete three-dimensional closure. Scale bars: 50 nm.

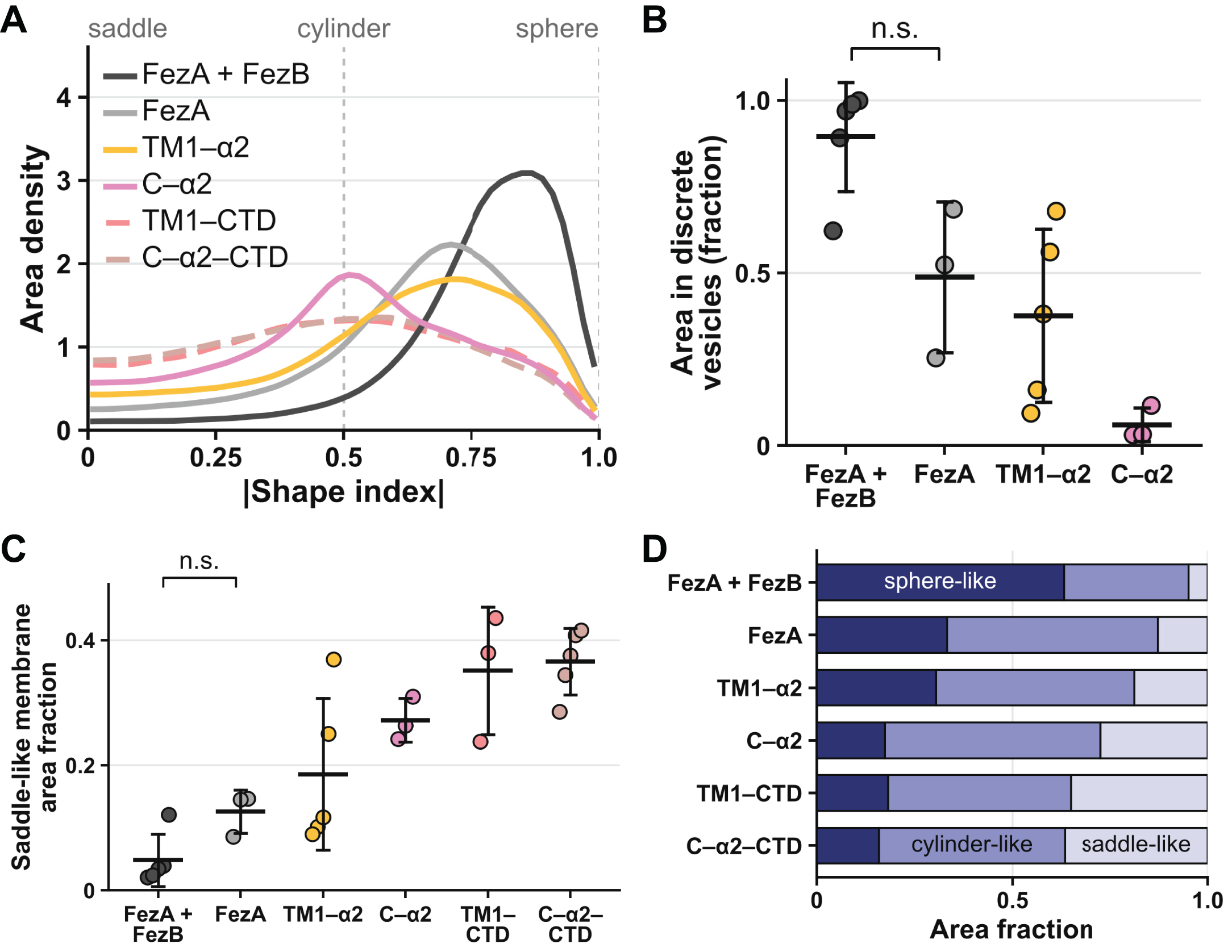

**Figure S9. Shape-index distributions and membrane area composition, related to Figure 6.**

(A) Area-weighted distributions of |S| for characteristic structures in the six constructs. Reference positions indicate ideal symmetric saddle (0), cylinder (0.5) and sphere (1). Dashed construct curves represent whorl-layer surfaces; shape estimates from weakly curved regions are especially sensitive to curvature-estimation noise. Distributions and shape classes include only elements with curvedness ≥ 0.02 nm^-1^, which make up 11%–26% (TM1–CTD) and 6%–12% (C–α2–CTD) of the whorl-layer area and 77%–100% of the vesicle or tubule area per tomogram. (B) Fraction of characteristic membrane area assigned to discrete vesicles in the four vesicle- or tubule-forming conditions. (C) Saddle-like membrane area fractions for the six constructs. *p* = 0.07 for the indicated FezAB versus FezA comparisons in B and C. Saddle-like local geometry is compatible with necks or junctions but is not specific to them. (D) Relative membrane area assigned to sphere-like, cylinder-like and saddle-like local shape classes for each construct (sphere-like, |S| ≥ 0.75; cylinder-like, 0.375 ≤ |S| < 0.75; saddle-like, |S| < 0.375). The area fractions describe the analyzed membrane surfaces, not counts of objects or independent fission events.

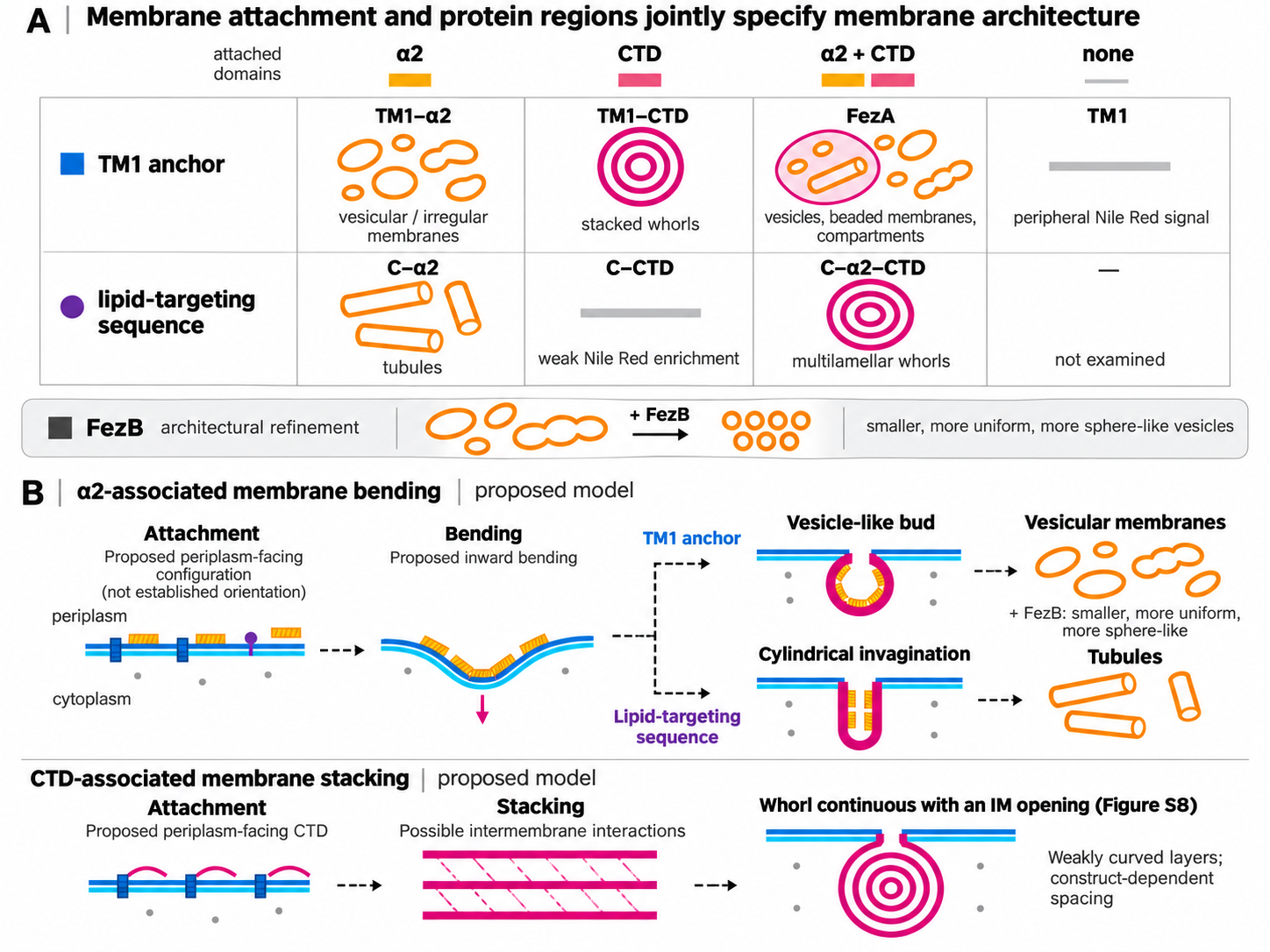

### Figure S10. Combinatorial control of membrane architecture by FezA domain composition, membrane attachment and FezAB coexpression.

(A) Matrix summarizing the predominant internal membrane architectures associated with combinations of the native TM1 or NlpA-derived lipid-targeting sequence and the α2 and CTD regions. Blue square, TM1; purple circle, intended lipid anchor; yellow, α2; pink, CTD. TM1 alone and C–CTD showed weak or predominantly peripheral Nile Red signal; the absence of internal structures was not established by the fluorescence data alone; the lipid anchor alone was not examined. FezAB coexpression is associated with smaller, more uniform and more sphere-like vesicles. (B) Proposed model for membrane morphogenesis in heterologous *E. coli*. A periplasm-facing configuration is illustrated as one possibility in *E. coli*; the accompanying study by Ferrara et al. supports cytoplasmic exposure of the FezA C-terminal region in native *C. difficile*. In the heterologous configuration shown, α2 is hypothesized to act from the periplasmic face of the inner membrane to promote inward bending. Native-anchor and lipid-targeted contexts favor vesicular and tubular architectures, respectively, for the α2-only constructs. CTD-containing combinations can favor multilamellar organization, potentially through interactions between apposed membrane surfaces; the observed whorl spacing depends on the construct (Figure 5G). The IM-connected whorl depicted is motivated by Figure S8. The arrows and depicted molecular interactions illustrate hypotheses rather than established temporal sequences, direct molecular bending or bridging, lipidation, native topology or membrane fission. Schematics are not to scale.

**Supplementary videos: the supplementary videos provide 3D visualizations of representative membrane architectures. The rendered models were prepared for visualization purposes only and were not used for quantitative membrane morphometry.**

**Video S1. Cryo-ET and three-dimensional segmentation of an *E. coli* cell coexpressing FezA and FezB, related to Figure 1.**
Part 1 (0–5 s): the NAD-filtered tomogram, slice by slice. Part 2 (5–16 s): the slices in reverse order, each with its own segmentation; inset, the three-dimensional model built up from the slices shown so far (box, volume; black frame, current slice). Part 3 (16–28 s): the model in the orientation of the tomogram, rotating once about the y axis. Dark blue, outer membrane (OM); light blue, inner membrane (IM); orange, vesicles (n = 282 in this tomogram); magenta, inner-membrane remodeling sites, including an Ω-shaped profile continuous with the IM. The envelope is drawn only where it was detected. Tops and bottoms of the vesicles are not resolved because of the missing wedge and are left open. Scale bars, 200 nm.

**Video S2. Cryo-ET and segmentation of *E. coli* cells expressing GFP alone, related to Figure 2.**
Part 1 (0–4 s): the tomogram, slice by slice (unfiltered reconstruction, smoothed for display). Part 2 (4–13 s): the slices in reverse order, each with its own segmentation; inset, the three-dimensional model built up from the slices shown so far. Part 3 (13–24 s): the model rotating once about the vertical axis. The OM and IM of four neighboring cells are segmented. Dark and light shades of one color mark the OM and IM of one cell. No conspicuous internal membranes were present, so only the envelope is segmented. Membranes are open at the top and bottom of the lamella. Scale bar, 200 nm.

**Video S3. Cryo-ET and segmentation of *E. coli* cells coexpressing FezB and GFP, related to Figure 2.**
Part 1 (0–4 s): a 64-nm slab of the tomogram (41 slices), slice by slice (unfiltered reconstruction, smoothed for display). Part 2 (4–12 s): the slices in reverse order, each with its own segmentation; inset, the three-dimensional model built up from the slices shown so far. Part 3 (12–24 s): the model rotating once about the vertical axis. The OM and IM of three neighboring cells are segmented. Dark and light shades of one color mark the OM and IM of one cell. No conspicuous internal membranes were present, so only the envelope is segmented. The model is a slab through the cells and is open at its top and bottom. Scale bar, 200 nm.

**Video S4. Cryo-ET and three-dimensional segmentation of an *E. coli* cell expressing FezA alone, related to Figure 2.**
Part 1 (0–9 s): the NAD-filtered tomogram, slice by slice. Part 2 (9–27 s): the slices in reverse order, each with its own segmentation; inset, the three-dimensional model built up from the slices shown so far. Part 3 (27–39 s): the model in the orientation of the tomogram, rotating once about the y axis. Dark blue, OM; light blue, IM; orange, vesicles (n = 621) and the membranes connected to them, including beaded membranes; magenta, large membrane-bound compartments, most containing vesicles. The field shows the lower part of the cell. The OM is not drawn where it lies at the border of the field. Tops and bottoms of vesicles and compartments are not resolved and are left open. Scale bars, 200 nm.

**Video S5. Cryo-ET and three-dimensional segmentation of an *E. coli* cell expressing TM1–α2, related to Figure 3.**
Part 1 (0–8 s): the NAD-filtered tomogram, slice by slice. Part 2 (8–24 s): the slices in reverse order, each with its own segmentation; inset, the three-dimensional model built up from the slices shown so far. Part 3 (25–36 s): the model in the orientation of the tomogram, rotating once about the y axis. Dark blue, OM; light blue, IM; orange, internal membranes: small vesicles, four larger compartments containing 32 of them, and one open folded membrane. The walls of the larger compartments are lobed, with a local curvature close to that of the small vesicles. The envelope is drawn only where it was detected. Tops and bottoms of the vesicles are not resolved and are left open. Scale bars, 200 nm.

**Video S6. Cryo-ET and three-dimensional segmentation of an *E. coli* cell expressing TM1–CTD, related to Figure 3.**
Part 1 (0–5 s): the NAD-filtered tomogram, every second slice. Part 2 (5–15 s): the slices in reverse order, each with its own segmentation; inset, the three-dimensional model built up from the slices shown so far. Part 3 (15–27 s): the model in the orientation of the tomogram, rotating once about the y axis. Dark blue, OM; light blue, IM; magenta, a multilamellar whorl filling the cell pole (up to 19 layers along one radius); orange, vesicles, including four large compartments and five smaller membrane profiles in the periplasm at the pole. In two opposite sectors the whorl layers are faint because of the missing wedge and are partly left open. Membranes are drawn only where they were detected or bridged between detected stretches. Scale bars, 200 nm.

**Video S7. Cryo-ET and three-dimensional segmentation of an *E. coli* cell expressing C–α2–CTD, related to Figures 5 and S8.**
Part 1 (0–3.5 s): the NAD-filtered tomogram, slice by slice. Part 2 (3.5–11 s): the slices in reverse order, each with its own segmentation; inset, the three-dimensional model built up from the slices shown so far. Part 3 (11–23 s): the model rotating once about the y axis. Part 4 (23–40 s): close-up of the inner-membrane remodeling site (field of view, 219 nm). The tomogram is shown slice by slice through the site, first alone and then with its segmentation. The model of this field, cut open at the last slice shown, then rotates once. During the rotation the OMs, the neighboring cell and the vesicles are hidden and the whorl layers are made translucent. Dark blue, OM; light blue, IM (of the C–α2–CTD-expressing cell and a neighboring cell); orange, intracellular membranes (a multilamellar whorl and an adjacent compartment); green, vesicles between the two cells, outside the cell envelope; magenta, inner-membrane remodeling site, where the IM opens and continues into the outer layers of the whorl. Membranes are drawn only where they were detected. Scale bars, 200 nm (parts 1–3) and 50 nm (part 4).

**Video S8. Cryo-ET and three-dimensional segmentation of the pole of an *E. coli* cell expressing C–α2, related to Figure 5.**
Part 1 (0–11 s): the IsoNet-processed tomogram, slice by slice. Part 2 (11–32 s): the slices in reverse order, each with its own segmentation; inset, the three-dimensional model built up from the slices shown so far. Part 3 (32–44 s): the model in the orientation of the tomogram, rotating once about the y axis. Dark blue, OM; light blue, IM; orange, intracellular membranes (69 tubules followed as closed profiles, and tubule walls cut lengthwise or obliquely); magenta, invaginations of the IM. Some circular profiles in single slices belong to elongated tubules, as the three-dimensional model shows. Undetected stretches of the envelope between detected ones are interpolated. Tubule ends lying in the plane of the section are left open. Scale bars, 200 nm.
